# Slimy different: mucin-type *O*-glycosylation mapping in TLR5-impaired mice and pigs - fresh perspectives on intestinal homeostasis

**DOI:** 10.64898/2026.12.03.771196

**Authors:** Fereshteh Ghazisaeedi, Leïla Bechtella, Jennifer Nazat Martinez-Medina, Till Robin Lesker, Łukasz Marcin Grześkowiak, Eva-Maria Saliu, Víctor Hugo Jarquín-Díaz, Marc Safferthal, Jürgen Zentek, Sofia Kirke Forslund-Startceva, Till Strowig, Kevin Pagel, Marcus Fulde

**Affiliations:** Institute of Microbiology and Epizootics, School of Veterinary Medicine at the Freie Universität Berlin, Robert-von-Ostertag-Str. 7, 14163 Berlin, Germany; Institute of Microbiology, University of Veterinary Medicine Hannover, Hannover, Germany; Veterinary Centre for Resistance Research (TZR), School of Veterinary Medicine at the Freie Universität Berlin, Robert-von-Ostertag-Str. 8, 14163 Berlin, Germany; Institute of Chemistry and Biochemistry, Freie Universität Berlin, Altensteinstraße 23A, 14195 Berlin, Germany; FritzHaber Institute of the Max Planck Society, Faradayweg 4-6, 14195 Berlin, Germany; Université Paris-Saclay, Univ Evry, CY Cergy Paris Université, CNRS, LAMBE, 91025, Evry-Courcouronnes, France; Charité – Universitätsmedizin Berlin, corporate member of Freie Universität Berlin and Humboldt-Universität, Berlin, Germany; Max Delbrück Center for Molecular Medicine (MDC), Berlin, Germany; Experimental and Clinical Research Center, a Cooperation of Charité-Universitätsmedizin and the Max-Delbrück Center, Berlin, Germany; Department of Microbial Immune Regulation, Helmholtz Centre for Infection Research (HZI), Braunschweig, Germany; Centre for Individualized Infection Medicine (CiiM), Hannover, Germany; Institute of Animal Nutrition, Department of Veterinary Medicine, Freie Universität Berlin, Berlin, Germany; Berlin Institute of Health at Charité – Universitätsmedizin Berlin, BIH Biomedical Innovation Academy, BIH Charité Junior Clinician Scientist Program, Charitéplatz 1, 10117 Berlin, Germany; DZHK (German Centre for Cardiovascular Research), Partner Site Berlin, Germany; Structural and Computational Biology, European Molecular Biology Laboratory, Heidelberg, Germany

**Keywords:** *O*-glycomics, *O*-glycan molecular networks, TLR5-deficiency, Fucosyltransferase 2, Intestinal homeostasis, Host-microbe interactions, Lewis antigens, Secretor status, Microbiota

## Abstract

At host-microbiota interface, TLR5-mediated flagellin sensing contributes to intestinal immune responses, microbial organization, and mucosal homeostasis. However, impaired TLR5-signaling does not necessarily result in overt inflammation, or pronounced microbiota alterations under physiological conditions, suggesting subtle mucosal adaptations may contribute to long-term alterations in host-microbe homeostasis.

We characterized the region-specific intestinal mucus *O*-glycans in inbred TLR5-deficient mice and outbred pigs carrying a function-impairing TLR5 variant. In mice, TLR5-deficiency was associated with reduced ileal sialylation. In pigs, FUT2 secretor status emerged as the major determinant of glycan diversity, while TLR5 impairment was associated with distinct, partly opposing changes in the *O*-glycome between secretor and non-secretor animals.

Integrative multi-omics analysis in pigs identified intestinal region-dependent associations among TLR5 functionality, FUT2 secretor status, mucosal glycosylation, host gene expression, and microbial community composition. Whereas FUT2 secretor status strongly influenced the glycome, TLR5 impairment was associated with more subtle, secretor-dependent changes in glycan structures. Together, our findings identify intestinal mucus *O*-glycosylation as a mucosal feature associated with impaired TLR5 sensing and highlight the importance of host genetic context in shaping these responses. Such glycosylation alterations may represent early mucosal signatures of disturbed host-microbiota homeostasis, with potential implications for long-term health and susceptibility to gastrointestinal disorders.

**Graphical Abstract:** 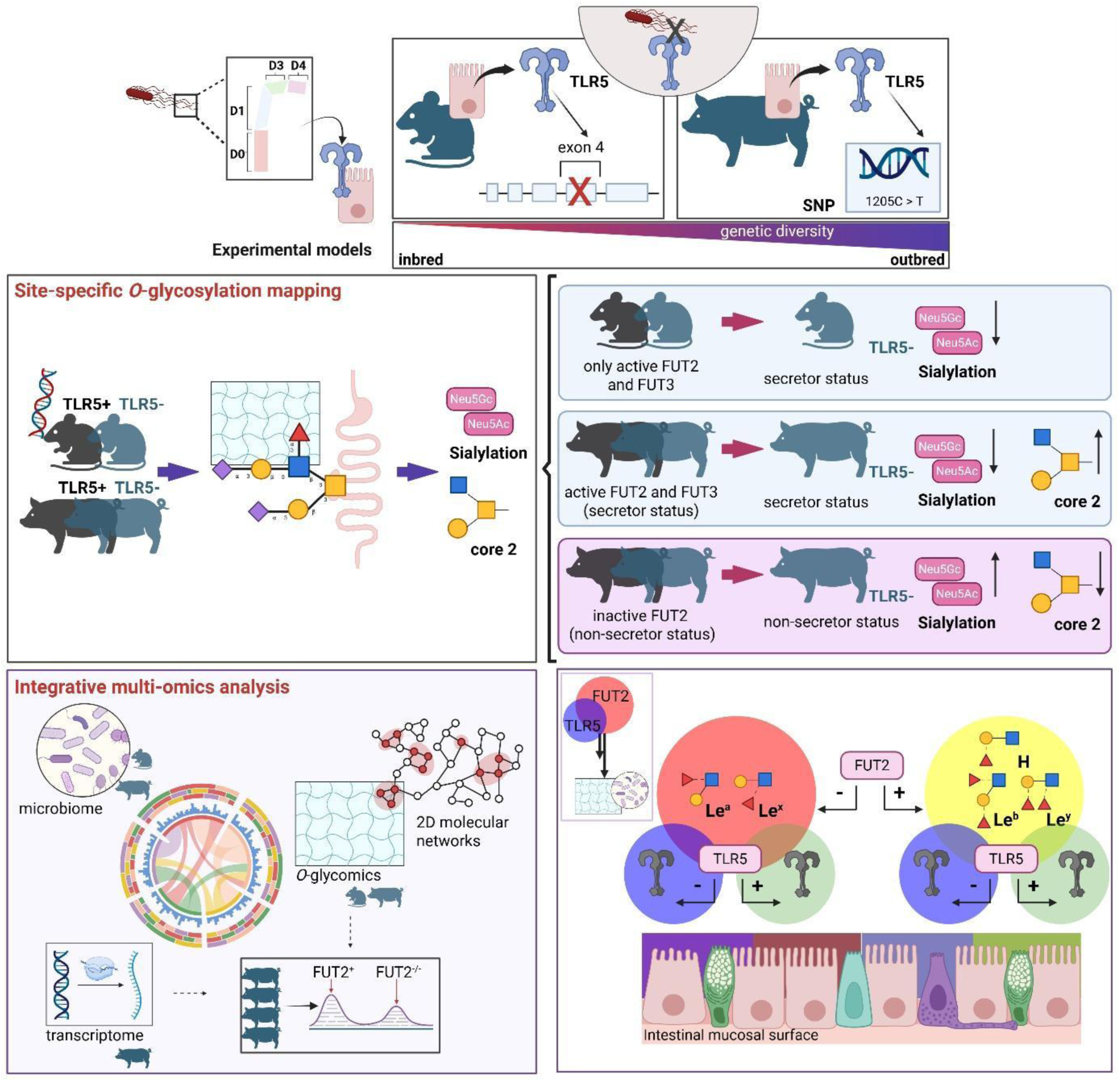

**Highlights:**

- We established the first site-specific intestinal mucus *O*-glycome atlas in murine and porcine models of TLR5-deficiency.
- TLR5-deficiency alters intestinal glycosylation despite limited microbiota changes under physiological conditions.
- Genetic diversity in outbred pigs uncovers complex, combinatorial host genotype effects on intestinal glycosylation.
- FUT2-dependent Lewis antigen status is the major driver of glycan diversity and microbiota profiles.

## Introduction

Intestinal homeostasis depends on the interplay among numerous factors, including but not limited to host genetics, environmental factors, lifestyle, and resident or transient gut microbial communities [1]. The epithelial barrier, including epithelial and immune cells, maintains this dynamic equilibrium by monitoring microbial signals and regulating host-microbe interactions [2]. Secreted mucus and mucin-type cell surface glycosylation form an additional host-intestinal lumen interface [1,2]. The mucus barrier consists primarily of heavily *O*-glycosylated mucins secreted by goblet cells. Mucin-type *O*-glycans structural diversity arises from up to eight core structures, that can be elongated and modified to generate complex antigenic motifs, including histo-blood group antigens (ABO and Lewis epitopes). Their terminal epitopes provide microbial recognition sites and metabolic substrates [3]. Beyond protective function, mucins in the outer mucus layer provide habitats and nutrient sources for commensal microbes capable of utilizing mucin glycans [1,3].

Host genetic alterations can disrupt intestinal homeostasis and are associated with inflammatory conditions by affecting three interconnected levels: immune recognition, mucus production, and glycan composition and terminal modification [4]. Toll-like receptor 5 (TLR5) recognizes bacterial flagellin and contributes to microbiota regulation and long-term mucosal homeostasis, as we have previously shown [5]. TLR5-deficiency or function-impairing variants have been associated with altered microbiota, increased susceptibility to inflammatory bowel disease (IBD), and metabolic syndrome [6]. However, TLR5-deficient mouse models suggest that loss of TLR5 alone is insufficient to induce pronounced microbial shifts or intestinal inflammation under physiological conditions and that disease development may require additional factors, including pathobionts and other modifiers of mucosal homeostasis over time [7]. TLR5-deficiency has also been shown to result in a thinner, disorganized mucus layer in mice [8]. Furthermore, sentinel goblet cells integrate microbial signals via TLR2, TLR4, and TLR5, promoting NLRP6-dependent MUC2 secretion [9]. These findings link TLR5-mediated immune recognition to mucus production and barrier organization beyond immune responses alone.

Alterations in mucin abundance or structure can increase susceptibility to microbial colonization. Membrane-bound mucins such as MUC1 may facilitate pathogen adhesion by serving as receptors for bacterial flagellin and adhesins [10,11]. Similarly, FUT2 loss-of-function mutations affecting terminal fucosylation and histo-blood group antigen expression are associated with increased risk of intestinal inflammatory diseases [12]. Conversely, terminally fucosylated glycans provide binding sites for bacterial adhesins recognizing FUT2-dependent Fucα1-2Gal motifs, promoting epithelial adhesion and microbial colonization [13].

The causal mechanisms underlying gastrointestinal disorders remain difficult to disentangle, particularly interactions among disease drivers and whether early alterations predictive of adverse outcomes can be detected under physiological conditions. Current approaches primarily investigate microbiota composition, proteomics, metabolomics, and host gene expression, individually or in combination. However, the functional contribution of glycan repertoires at the host-microbiota interface despite alteration in clinical conditions remains largely underexplored [14].

This knowledge gap partly reflects the analytical challenges of highly branched, isomeric mucin-type *O*-glycans, which require advanced analytical strategies beyond mass spectrometry alone, including orthogonal techniques [15]. Released *O*-glycans are typically separated by liquid chromatography (LC) using porous graphitized carbon (PGC) stationary phase for isomeric separation, followed by *O*-glycan structural identification through tandem mass spectrometry (MS/MS) in negative ionization mode [16,17]. Organizing and interpreting these complex datasets in relation to extensive glycan structural diversity and biological functions remains challenging [18]. Because glycan recognition in host-microbe interactions depends on local three-dimensional structure and terminal motifs, clustering glycans by terminal substructures offer a relevant visualization strategy [19]. Molecular networks group structurally related molecules by MS fragmentation spectral similarity, which in *O*-glycomics are highly diagnostic of glycan regio- and stereochemistry [20,21]. Therefore, we expect these networks to facilitate *O*-glycan assignments, data organization, and interpretation of structural relationships.

We investigated whether impaired TLR5 functionality is associated with intestinal mucus glycosylation alterations under physiological conditions and how these relate to microbiota composition, other molecular layers, and host genetic diversity. We established the first site-specific intestinal mucus *O*-glycosylation map and comprehensive *O*-glycan repertoire in TLR5-impaired inbred mice and genetically diverse outbred pigs. Both models were studied under physiological conditions, defined as clinically healthy animals without experimental inflammatory or infectious challenges. Mice showed modest TLR5-associated glycomic alterations, a shared blood group antigen repertoire and largely stable microbial communities. In pigs, FUT2-dependent secretor status provided additional variability to investigate the interplay between impaired immune sensing and naturally occurring glycosylation variations. Integrating porcine glycomic, transcriptomic, and microbiome datasets enabled us to explore the respective and interacting associations of TLR5 functionality and host glycosylation genetics at the host-microbe-glycan interface.

## Results

### Intestinal *O*-glycome is shaped by host species, genetics, and anatomical sites

#### Mouse and pig *O*-glycomic profiles

The *O*-glycomics of mucus from the gastrointestinal segments ileum, colon, and cecum of eight TLR5⁺/⁺ (WT) and eight TLR5⁻/⁻ (TLR5-d) mice and pigs (48 samples), resulted in two glycan repertoires of 70 *O*-glycan structures in murine and 77 in porcine mucus (Supplementary Table 1). Identified glycans were highly diverse, and the two species showed markedly different profiles, with only 13 overlapping structures. We observed a higher inter-individual variability in glycosylation patterns in outbred porcine compared to inbred murine profiles (Figure S1). While the coefficients of variation (CV) in each species were approximately 70%, within the four replicates of the same tissue and TLR5 status, the inbred mice showed a median CV value of 15%, against 54% for the outbred pigs (Figure S1a). Indeed, highly fucosylated Lewis^b/y^ epitopes, biocatalysed by fucosyltransferase 2 (FUT2) [12], were detected in half of the pigs exclusively. Considering replicates of same tissue and FUT2 status made the median CV drop to 33% for the outbred pigs (Figure S1b). Porcine samples were classified as non-secretors (FUT2^⁻/⁻^) or secretors (FUT2^⁺^), according to the absence or presence of blood group H (BG-H) and Le^b/y^ epitopes. The murine samples were assessed using the same criteria, and all exhibited a FUT2^+^ phenotype, characterized by the presence of BG-H, however Le^b/y^ epitopes were not detected.

#### Porcine *O*-glycans molecular networks

To better visualize the extensive pig *O*-glycan repertoire, *O*-glycomics data were projected into two-dimensional molecular networks (Figure 1). In both porcine groups defined by FUT2 status, the molecular networks effectively grouped glycans with related structural motifs. As expected, FUT2^+^ pigs showed a higher number of fucosylated structures, including those carrying blood group H and Le^b/y^ epitopes. Additionally, H3 epitopes (core Fucα1,2Gal) were present. Neutral glycans were distinguished from glycans negatively charged by sialic acids, sulfate groups, or both. Terminal GlcNAcα1,4 capping, frequently observed in murine, porcine and human gastrointestinal glycosylation [22,23], and reported to act as a natural antibiotic to inhibit the growth of the gastric pathogen *Helicobacter pylori* [24], was also detected on various structures elongated with galactose. Structures that were both fucosylated and sialylated were grouped with sialylated *O*-glycans, likely due to sialic acid fragments dominating the MS/MS spectra. Similarly, fucosylated and sulfated structures were found in the sulfated *O*-glycan group. Notably, Le^a/x^-containing glycans were separated and consistently sulfated, unlike other BG motifs. The sulfated structures systematically showed a sulfate group on the GlcNAc of *O*-core 2, 3 or 4. In the sialylated glycans cluster, Neu5Ac- and Neu5Gc-containing glycans were separated. The Sd^a^ antigen Neu5Acα2-3(GalNAcβ1-4)Gal, as well as Neu5Gcα2-3(GalNAcβ1-4)Gal, could be found on two glycans, only detected in FUT2^+^ animals. To simplify the networks’ interpretation throughout the manuscript, glycosylation sub-motifs were highlighted in colors.

**Figure 1:**
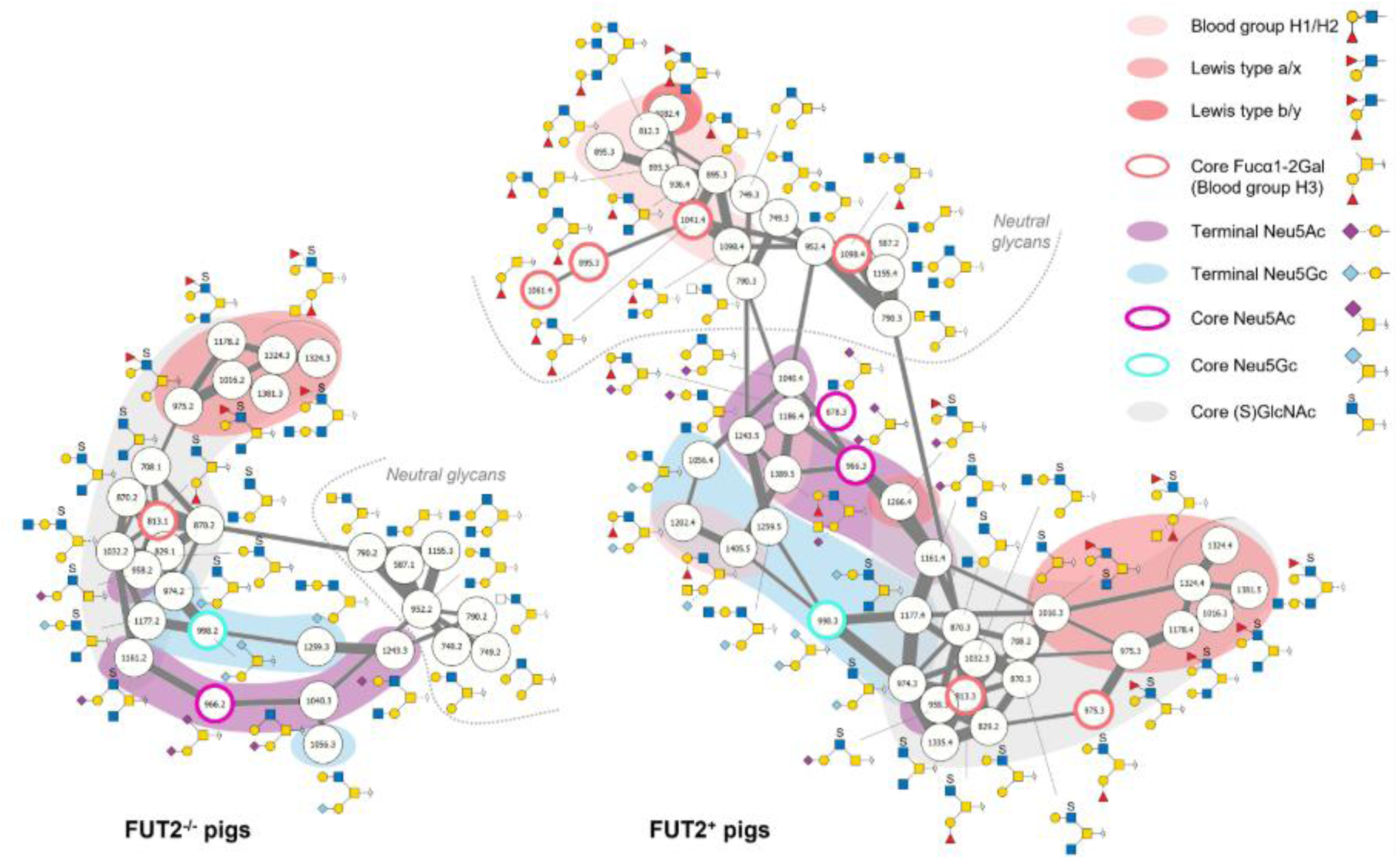
***O*-glycosylation mapping in FUT2^-/-^ and FUT2^+^ porcine intestinal mucus.** The molecular networks were generated using 45 identified glycans from FUT2^-/-^ and 75 from FUT2^+^ porcine mucus, based on a minimum cosine similarity threshold of 0.55 and at least four matched peaks for fragmentation spectra pairing. Each node represents a glycan structure, and edge thickness between nodes indicates the degree of spectral similarity. Subgroups are highlighted based on shared glycosylation motifs, as defined in the legend. Glycan structures are depicted using the Symbol Nomenclature for Glycans (SNFG) [70]. All assigned structures with their corresponding relative peak areas are listed in Supplementary Table 1.

#### Intestinal host species and site-specific *O*-glycosylation

*O*-glycans differed across intestinal segments in both species (Figure 2a). Overall, initiation with core 2 dominated the identified glycans, although their relative abundance decreased from proximal to distal intestine in both species (*O*-core). Porcine mucus exhibited greater structural diversity, with roughly twice the levels of *O*-cores 1 and 4 compared to murine mucus. Glycan length (#Monosaccharides) was greater in mice mucus compared to pigs, with an increase by one monosaccharide from ileum to colon and cecum. In FUT2^-/-^ pigs, glycans gained one monosaccharide from the proximal to the distal parts of the intestine, but not in the FUT2^+^ group. Notably, in the proximal intestine, *O*-glycans of FUT2^−/−^ pigs were one monosaccharide shorter than those of FUT2^+^ pigs (*p-*value=0.001). Shorter and truncated mucin *O*-glycans have previously been associated with post-weaning diarrhea in pigs, active ulcerative colitis in humans, and germ-free mice [18].

**Figure 2:**
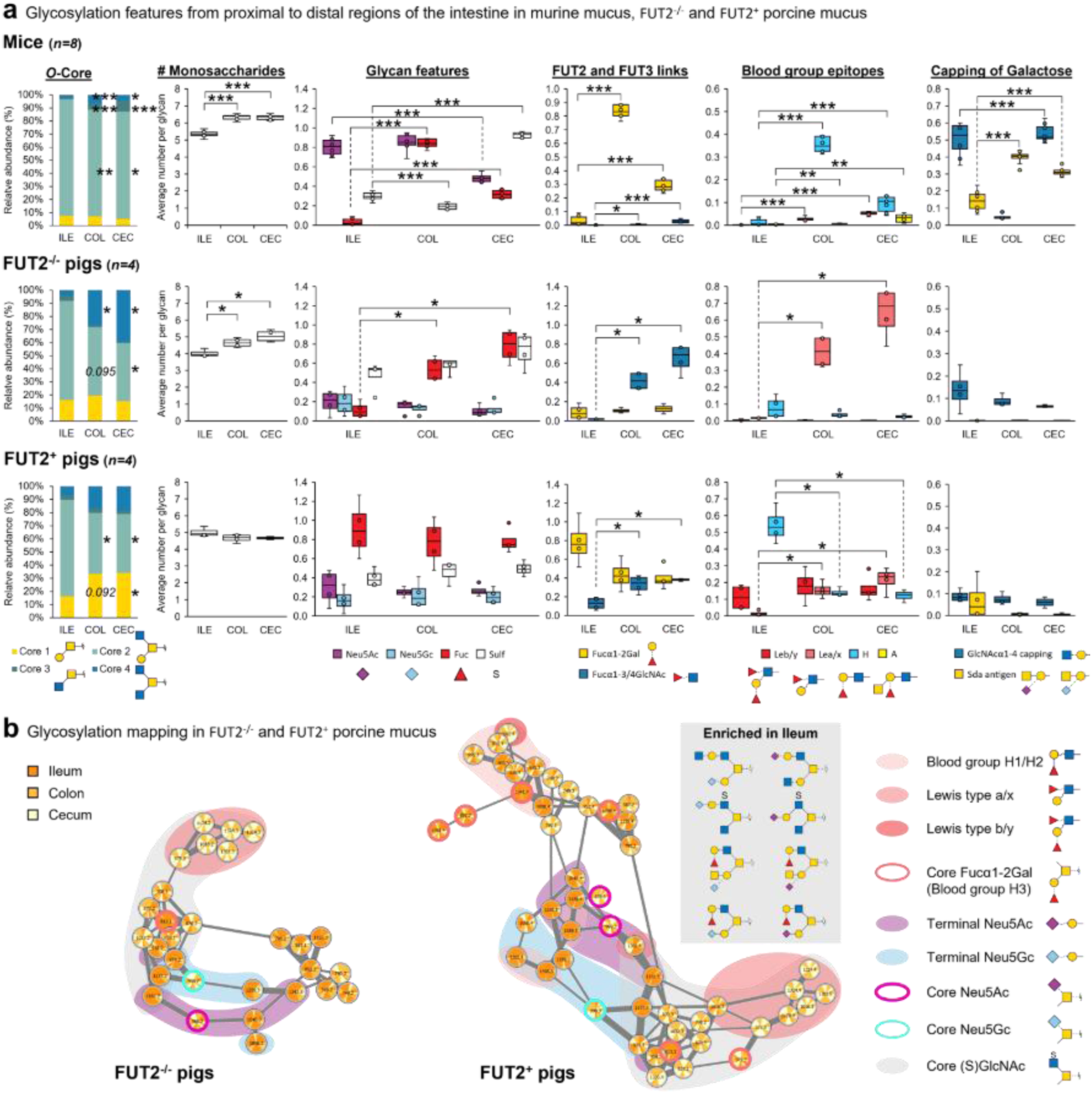
***O*-glycosylation profiles in murine and porcine ileum, colon, and cecum mucus. a** Glycosylation features abundance from proximal to distal regions of the intestine in murine mucus, FUT2^-/-^ and FUT2^+^ porcine mucus. Core structures are shown as relative peak areas, while other glycan features are presented as the average number per glycan. Unequal variance t-test was performed between ileum and colon or cecum (with FDR correction *adj. p ≤ 0.05; ** adj. p ≤ 0.01; *** adj. p ≤ 0.001). **b** Glycosylation molecular networks in FUT2-/- and FUT2+ porcine mucus. Each node represents a glycan structure, and a pie chart shows its relative abundance across tissue locations based on LC peak areas. All assigned structures with their corresponding relative peak areas are listed in Supplementary Table 1. ILE: ileum; COL: colon; CEC: cecum.

Murine mucus contained a variety of negatively charged glycans, either through sulfation or sialylation with Neu5Ac (Glycosylation features). Relative to the ileum, sulfation decreased in the colon and rose markedly in the cecum, whereas sialylation remained stable in the colon but decreased in the cecum. Overall cecal mucus showed a predominance of charged glycans, with 1.41±0.03 negative charges per glycan, in contrast to 1.07±0.06 in the ileum and colon. In both FUT2^-/-^ and FUT2^+^ pigs, *O*-glycans exhibited stable negative charges, with an average of 0.90±0.14 charges per glycan over all intestinal segments. Sialylation was higher in FUT2^+^ pigs, with similar proportions of Neu5Ac and Neu5Gc, while sulfation was more abundant in FUT2^-/-^ pigs.

BG-epitopes and fucosylation varied significantly between species and intestinal segments. In mice, H, A, and Le^a/x^ antigens were detected. The predominant BG-H antigen was most abundant in colon (0.83±0.05 units/glycan) while Le^a/x^ and A antigens were mostly detected in the cecum. Total fucosylation (Fuc) and fucose linkages Fucα1,2Gal and Fucα1,3/4GlcNAc (FUT2 and FUT3 links) mirrored these trends. In FUT2^-/-^ pigs, Le^a/x^-harboring glycans were detected, primarily in the cecum (0.6±0.09 units/glycan), and colon (0.4±0.01 units/glycan). Reflecting this, total fucosylation and GlcNAc-fucosylation by FUT3 increased steadily from ileum to cecum. Notably, in both species irrespective of TLR5 or FUT2 status, Fucα1,3/4GlcNAc motif, biocatalysed by FUT3, increased significantly from ileum to colon and cecum. In FUT2^+^ pigs, Le^a/x^ epitope abundance also increased toward the distal gut (+0.2 units/glycan), while Le^b/y^ epitope abundance remained constant. The predominant BG-H showed the highest abundance in ileum (0.63±0.17 units/glycan), and lower contents in colon and cecum (0.13±0.03 units/glycan). Ileal FUT2-fucosylation (Fucα1,2Gal) may compensate for lower proximal FUT3-fucosylation, potentially explaining the absence of significant differences in total fucosylation (Fuc) across intestinal segments.

Galactose capping with GlcNAcα1,4 or Sd^a^ antigen was ubiquitous but variable across murine intestinal segments. GlcNAcα1,4 capping was notable in ileum and cecum, while Sd^a^ antigen abundance was higher in colon and cecum. In pigs, galactose capping was less frequent and showed no significant variation across intestinal segments. However, molecular networks (Figure 2b) revealed additional segment-specific glycosylation patterns beyond abundance-based analyses. Few structures were ileum-specific, including two structures harboring Sd^a^ antigen detected only in FUT2^+^ pigs. Ileum-enriched structures were highly modified, branched *O*-core 2 or 4 lacking accessible terminal galactose. Modifications included sialylation, Sd^a^ antigen, BG-H, and sulfation. Sulfated structures in both pig groups were mostly abundant in the colon and cecum, except when also containing sialic acids or Fucα1-2Gal motifs. Conversely, in both FUT2^-/-^ and FUT2^+^ pigs, sialylated glycans were mostly found in ileum samples, except for truncated core 1-sialylated forms, enriched in distal segments.

#### Impact of TLR5-deficiency on mucosal glycosylation

We compared the glycome along the intestinal tract between WT and TLR5-d in murine and porcine models (Figure 3). In mice, the sialylation in the ileum mucus was significantly reduced with TLR5-deficiency, from 0.87±0.04 in WT to 0.74±0.04 sialic acids/glycan. As porcine data was divided into FUT2 phenotypes, the intestinal regions were paired together (*n=6*). The FUT2^-/-^ and FUT2^+^ glycomes showed distinct responses to TLR5-deficiency (Figure 3a). *O*-core 2 structures abundance decreased by 13% in FUT2^-/-^ pigs, but increased by 14% in FUT2^+^pigs, however significant only in the FUT2^+^ phenotype after FDR correction. In FUT2^-/-^ pigs, sialic acids Neu5Gc and Neu5Ac increased by 0.1 units/glycan on average with TLR5-deficiency (however non-significant after FDR correction). In FUT2^+^-TLR5-deficient pigs, Neu5Gc levels were significantly lower, with a decrease of 0.2 units/glycan compared to FUT2^+^-WT pigs. This decrease in sialylation with TLR5-deficiency was consistent with observations in mice, also presenting an FUT2^+^ phenotype. Sulfation increased in FUT2^+^-TLR5-deficient pigs. We observed no significant changes in the overall negative charge of glycans. In FUT2^+^-TLR5-deficient pigs, consistent with increased FUT2 activity, Fucα1,2Gal motifs significantly increased by 0.2 units/glycan. In summary, FUT2^+^-pigs exhibited a clearer response to TLR5-deficiency, suggesting higher FUT2 activity (↑Fucα1,2Gal), but also affecting other glycosylation features (↑core 2 ↓sialylation ↑sulfation).

**Figure 3:**
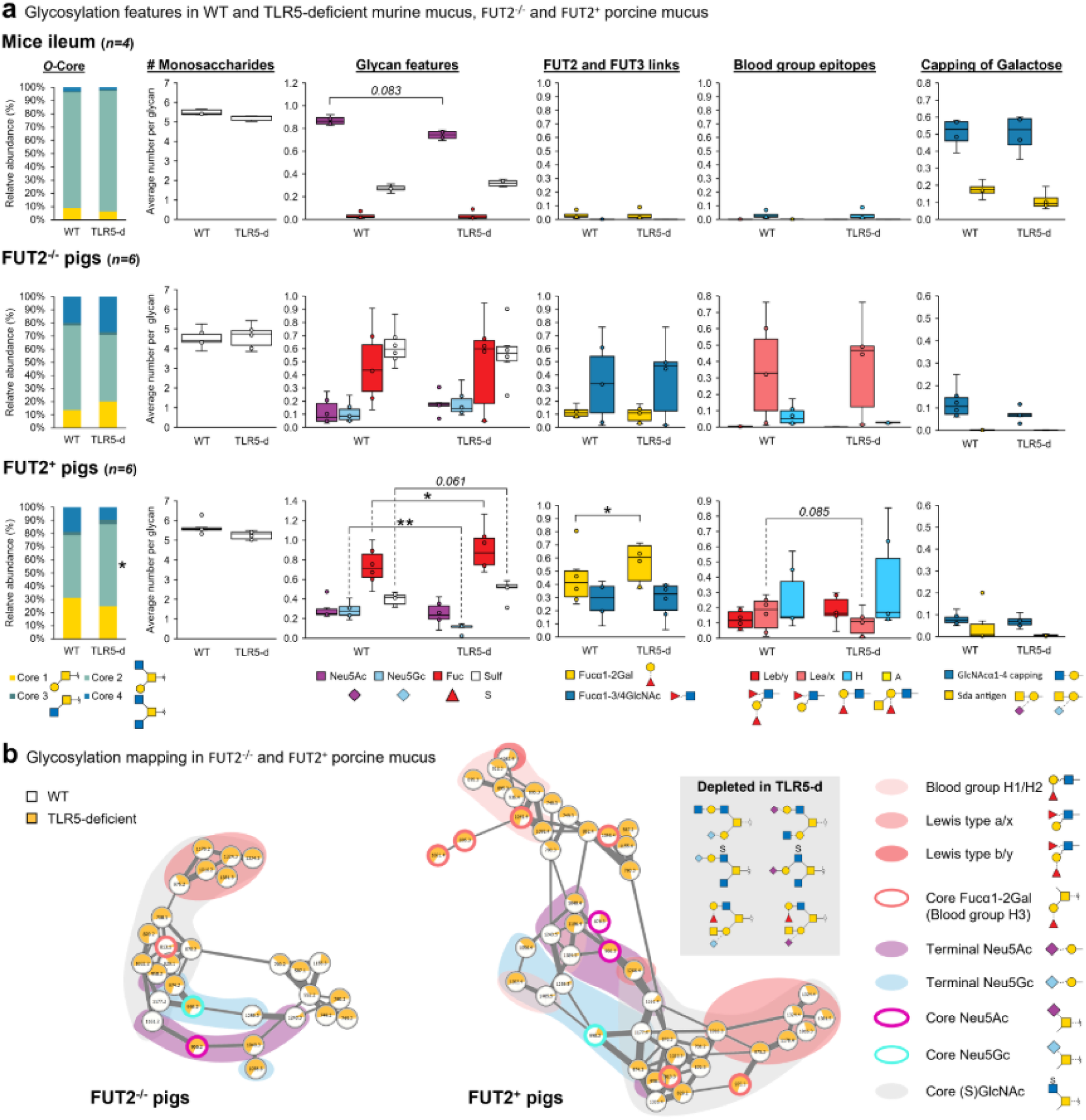
***O*-glycosylation profiles in murine and porcine of wild-type (WT) and TLR5-deficient genotypes. a** Relative abundance of glycosylation features in murine ileum mucus, FUT2^-/-^ and FUT2^+^ porcine mucus. Core structures are represented by relative peak areas, while other glycan features are shown as the average number per glycan. Statistical comparisons were performed between genotypes, using WT animals as references. t-test paired by tissue was applied between TLR5-d and WT (with FDR correction *adj.p ≤ 0.05; ** adj. p ≤ 0.01; *** adj. p ≤ 0.001). **b** Glycosylation molecular networks in FUT2-/- and FUT2+ porcine mucus. Each node represents a glycan structure, and a pie chart displays its relative abundance across genotypes based on LC peak areas. All assigned structures with their corresponding relative peak areas are listed in Supplementary Table 1. ILE: ileum; COL: colon; CEC: cecum.

Although restricted to ileum samples, TLR5-deficient samples exhibited lower levels of GlcNAcα1,4 and Sd^a^ antigen. The molecular networks (Figure 3b) highlighted these branched and highly modified structures as depleted in the TLR5-deficient animals. Further investigation showed an increased number of galactoses in *O*-glycans from the colon and cecum of FUT2^+^-TLR5-deficient pigs (Figure S2). Interestingly, this did not reflect the number of free terminal galactoses. Together with the increased FUT2 activity observed in TLR5-deficient animals, this suggests that the additional galactose residues are capped by α1,2-linked fucoses, forming Fucα1,2Gal motifs.

Together, these findings reveal host species- and intestinal segment-specific *O*-glycosylation, organized into motif-driven clusters. TLR5 impairment was associated with limited, context-dependent alterations in *O*-glycan cores, sialylation, sulfation, and fucosylation. FUT2 phenotype substantially contributed to porcine glycan variability. Importantly, some TLR5-associated changes differed in direction between FUT2 phenotypes, highlighting the interplay between host glycosylation background and TLR5 functionality.

### Host species and intestinal sites drive microbiota composition, with subtle TLR5- and FUT2-associated microbial signatures

#### Microbial composition across GI tract subsegments by TLR5-genotype

We compared gut microbiota diversity and composition in TLR5-deficient mice and pigs relative to WT individuals under physiological conditions. In mice, microbial richness was comparable across intestinal segments between groups. Diversity and evenness were non-significantly higher in WT animals at the ileum. In pigs, microbial richness, diversity, and evenness were lower in the colon and cecum but higher in the ileum of TLR5-deficient animals compared to WT (Figure S3a-c). Permutational multivariate analysis of variance (PERMANOVA) showed that TLR5 impairment explained 3.2% and 7.03% of microbiota composition variance in mice and pigs, respectively, whereas intestinal segments explained 47.19% and 21.87% (*p* < 0.05; Figure S3d-g and supplementary Table 2).

We compared the abundance of mucin-associated bacterial genera between WT and TLR5-deficient groups, focusing on taxa with mucus-binding proteins or enzymes targeting fucosylated, sialylated or sulfated glycans. Based on previous studies, these included *Ruminococcus*, *Faecalibacterium, Dorea, Akkermansia, Clostridium, Lachnospira,* and other Lachnospiraceae genera [25,26]. In mice, *Staphylococcus* and *Clostridium sensu stricto 1* were more abundant in TLR5-deficient individuals across intestinal segments (Figure S4a). Lachnospiraceae members and *Roseburia,* which include flagellated commensals interacting with TLR5 [27], were less abundant in the ileum. Together with reduced ileal sialylation, these findings suggest potentially altered microbiota-mucin glycan interactions in ileum. In pigs, *Faecalibacterium*, *Dorea,* Lachnospiraceae UCG-001, and *Ruminococcus torques* tended to increase, and *Roseburia, Lactobacillus,* Lachnospiraceae UCG-004, and *Bifidobacterium* tended to decrease in TLR5-d individuals across intestinal segments. However, none of these porcine comparisons were statistically significant (Figure S4b). The *Roseburia* trend may reflect altered TLR5-mediated interactions with these flagellated commensals, as previously reported [28], while increased *Ruminococcus torques abundance* could be consistent with altered mucin glycan degradation.

#### Microbial composition across GI tract by FUT2-status in pigs

Given the differences in glycosylation patterns, we evaluated microbial diversity and composition in a subset of pigs stratified by FUT2 secretor phenotype. In FUT2^-/-^ pigs, we observed a higher richness, diversity, and evenness in the ileum, while the alpha diversity indices tended to decrease in the FUT2^+^ pigs. In the FUT2^-/-^ group, cecal and colonic alpha diversity indices were lower in TLR5-d group compared to WT, a pattern not observed in FUT2^+^ pigs (Figure S5). Despite the high intra-individual variability in ileum, *Bifidobacterium* was more abundant in FUT2^+^ pigs, consistent with reported preference of *Bifidobacterium bifidum*, *B. adolescentis*, *B. catenulatum/pseudocatenulatum* for fucosylated glycans [29]. This association supports a potential contribution of host glycosylation to microbial composition.

Overall, *Roseburia* was the only bacterial genus showing a consistent tendency towards reduced abundance with TLR5-impairment across both species. In addition, glycan-associated taxa, including *Ruminococcus torques* in TLR5-deficient pigs and *Bifidobacterium* in FUT2^+^ pigs, suggest subtle associations between host genetics, mucosal glycosylation, and microbiota composition.

### Transcriptomics of porcine intestinal tissues reveal TLR5- and FUT2-associated glycosylation and immune responses

#### RNA-bulk analysis of the porcine intestinal tissues

We compared transcriptomes of porcine mucus-associated tissues according to TLR5-functionality and FUT2 status under physiological conditions. At nominal significance (raw-*P* < 0.05), 1812 and 1071 genes were differentially expressed in the colon between TLR5 genotypes and FUT2 phenotypes, respectively. In the ileum and cecum, 390-440 genes showed nominal differential expression depending on the comparison (Figure S6a, Supplementary Table 3). Following multiple testing corrections, 22 genes in TLR5 comparisons and 7 genes in FUT2 phenotype comparisons remained significant.

#### TLR5-associated alterations in the intestinal transcriptome

Impaired TLR5 functionality was not associated with altered basal expression of toll-like receptors, including TLR5, or major components of their canonical downstream signaling pathways under physiological conditions. Instead, transcriptional differences involved antimicrobial defense, mucosal immunity, epithelial barrier maintenance, and glycosylation remodeling (Figure S6b-c).

The most prominent change was consistent downregulation of PLA2G2A across the ileum, colon, and cecum. This secreted phospholipase has antibacterial activity against bacterial membrane phospholipids [30] and is induced by microbial stimuli through TLR- and NF-κB-dependent signaling. GP2, an antimicrobial glycoprotein involved in bacterial binding and limiting epithelial attachment, was markedly downregulated in the colon [31]. Mucosal immune mediators were similarly reduced, including IL1B, CCL17, and CXCL11 in the colon and IL17C in the cecum.

In addition, several epithelial maintenance and glycosylation-related genes showed nominal differential expression. In the colon, IL22, involved in epithelial antimicrobial defense and epithelial regeneration was decreased. CHI3L1 and TFF3, both associated with epithelial survival and repair, were downregulated in the colon. Glycosylation-related remodeling genes also showed segment-specific regulation. FUT7, an α1,3-fucosyltransferase involved in immune cell trafficking and regulated by NF-κB signaling, was downregulated in the colon [32]. Likewise, B3GALNT1, involved in glycosphingolipid biosynthesis, and SULT1A3, a sulfotransferase responsible for sulfate transfer to glycoconjugates, were decreased in the colon. Conversely, GALC, involved in glycosphingolipid degradation and galactose recycling, was increased in the colon and cecum. This pattern was correlated with increased galactose abundance observed in glycomics of these segments in TLR5-deficient animals.

Pathway enrichment further supported these gene-level findings (Figure S7, Supplementary Table 4). Downregulated genes were enriched in immune-associated pathways, including cytokine–cytokine receptor interaction in the colon and cecum and chemokine signaling, IL-17 and NF-κB signaling, Th17- and Th1/Th2-cell differentiation, intestinal IgA networks, and antigen processing and presentation in the colon. Conversely, upregulated genes were enriched in ECM–receptor interaction, focal adhesion, and PI3K–Akt signaling pathways in the ileum and colon, consistent with altered extracellular matrix and cell-adhesion processes.

#### FUT2^+^ phenotype-associated alterations in the intestinal transcriptome

FUT2 status-based comparisons revealed fewer and distinct transcriptional changes than the TLR5 comparisons. FUT2-gene expression closely mirrored the glycomic phenotypes: tissues harboring only Le^a/x^ antigens showed none/minimal FUT2 expression, whereas tissues with BG-H/Le^b/y^ exhibited high FUT2 expression (Figure S6b-c). B4GALNT2 and the B4GALNT2-like transcript (LOC110255214) involved in GalNAc transfer to galactose generating Sd^a^ antigen, were consistently upregulated in FUT2⁺ tissues across intestinal segments. Reduced B4GALNT2 expression has previously been associated with colorectal cancer and mucosal barrier dysfunction [33]. Fewer pathways were significantly enriched than in TLR5 comparisons. In FUT2⁺ colon tissues, pathways associated with immune priming, particularly IL-17 signaling and cytokine–cytokine receptor interaction, were enriched, whereas oxidative phosphorylation was downregulated in the ileum and colon (Supplementary Table 4).

Together, the transcriptomic data indicate that impaired TLR5 functionality and FUT2 secretor status shape distinct baseline transcriptional patterns in the healthy intestine, involving antimicrobial defense, mucosal immune responses, epithelial remodeling, and glycosylation.

### Integrated multi-omics analyses reveal host-microbe interaction signatures associated with TLR5 and FUT2 in pigs

#### Reduced representation of health-associated taxa in FUT2^-/-^ animals within *O*-glycome molecular networks

Glycan-centered molecular networks visualized co-occurrence patterns between glycan structures and microbial taxa. Bacterial genera were classified as health-associated or taxa triggering inflammatory responses based on literature [23,29,34–36]. The ratio of health-associated to potentially dysbiosis- or inflammation-associated taxa was lower in FUT2^⁻/⁻^ animals (Figure 4), particularly at the luminal mucus interface enriched in Le^a/x^ antigens and terminal sialic acids (Neu5Ac, Neu5Gc). Conversely, FUT2^⁺^ animals showed greater representation of health-associated taxa.

**Figure 4:**
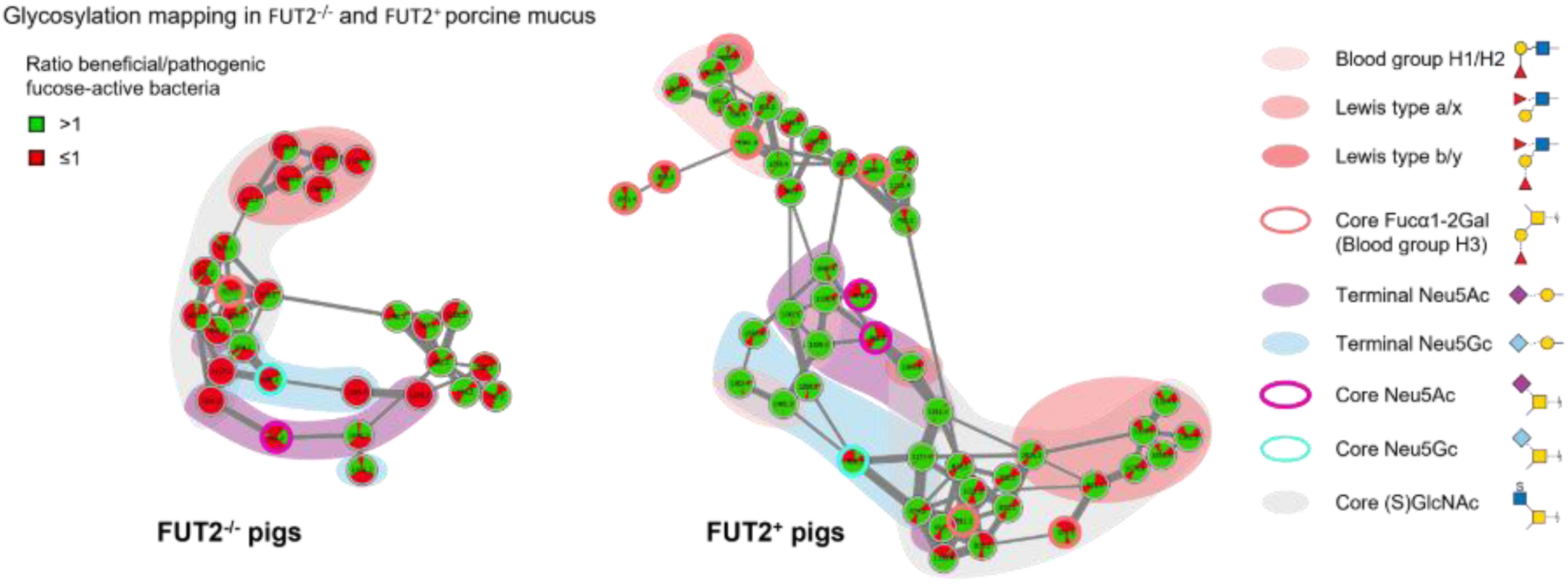
Network-based mapping of *O*-Glycosylation profiles related to health-related taxonomic ratios in the intestinal mucus of FUT2^-/-^ and FUT2^+^ pigs. Glycosylation mapping in FUT2^-/-^ and FUT2^+^ porcine mucus. Molecular networks were generated using 45 identified glycans for the FUT2^-/-^ group and 75 for the FUT2^+^ group. Each node represents a glycan structure, and a pie chart indicates its relative abundance across taxonomic ratios based on LC peak areas. The taxonomic ratios were calculated using the abundances of *Bifidobacterium, Blautia, Oscillospira, Eubacterium hallii group* (health-associated taxa) over the ones of *Campylobacter, Clostridium sensu stricto 1, Succinivibrio, Helicobacter* (taxa potentially associated with dysbiosis and/or triggering inflammatory responses). Edge width between nodes reflects the degree of spectral similarity. Sub-groups are identified and highlighted according to glycosylation sub-structures indicated in legend. All assigned structures with their corresponding relative peak areas are listed in Supplementary Table 1, and detailed fragmentation data are provided in Supplementary Information 1. ILE: ileum; COL: colon; CEC: cecum.

#### Integrative network analysis linking glycomics, microbiota, and transcriptomics

Integration of mucus glycomics, mucus-associated microbiota, and host transcriptomics identified region-specific host–microbe signatures. TLR5-deficient and WT animals showed distinct clustering in the ileum compared with the cecum and colon (Figure 5a). Lewis antigen structures-associated clustering was also reflected in microbial and gene expression profiles at Component 1 (Figure S8).

**Figure 5:**
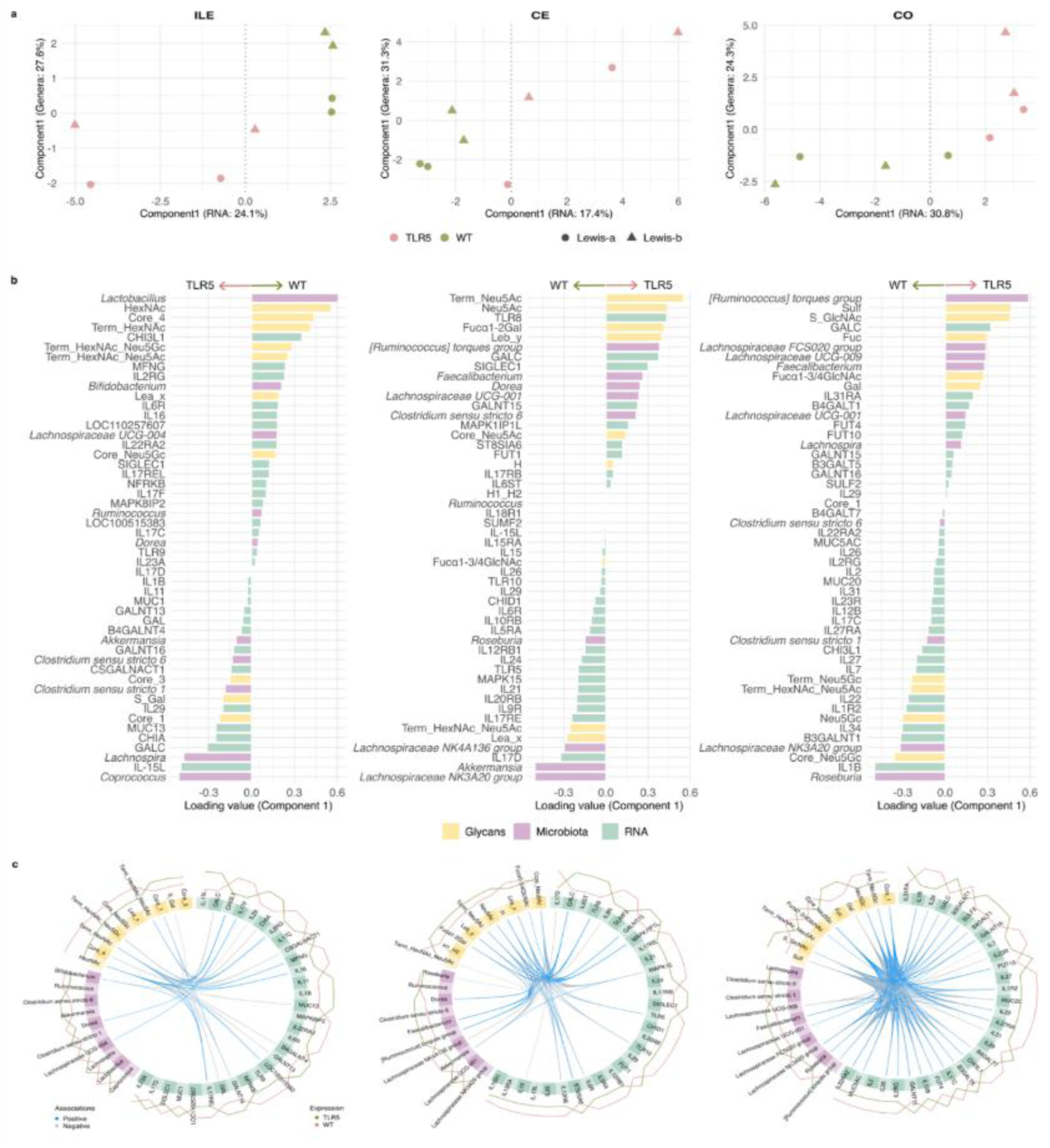
Feature associations supervised by TLR5 functionality and evaluated across intestinal segments. **a** Scatterplots showing component 1 of the RNA (x-axis) and genus-level microbiota (y-axis) data. In the ileum, WT pigs were positioned towards the positive RNA and microbiota components. A smaller separation between Lewis-a and Lewis-b pigs was also observed. In the cecum and colon, TLR5-d pigs were positioned towards the positive RNA component, whereas WT pigs tended to cluster along the negative microbiota component. These patterns indicate segment-dependent discrimination between TLR5 functionality groups. **b** Barplots showing component 1 loading values of discriminant variables identified by multiblock partial least squares discriminant analysis. In the ileum, positive and negative loadings characterize WT and TLR5-d pigs, respectively, whereas the opposite pattern occurs in the cecum and colon. **c** Circos plots showing Pearson correlations (rho > 0.75) between selected variables across the three datasets. Yellow, purple and green indicate glycan, genus-level microbiota and RNA variables, respectively, discriminating component 1 (see b). Inner blue and gray lines represent positive and negative correlations, respectively. Outer lines represent group-specific mean values for each variable (WT in pink and TLR5-d in green), with increasing distance from the center indicating higher mean values. C1: component 1; C2: component 2; WT: wild-type pigs; TLR5-d: pigs with impaired TLR5 functionality; ILE: ileum; CE: cecum; CO: colon.

Across omics layers, TLR5 impairment was associated with reduced *Roseburia* abundance, enrichment of the *Ruminococcus torques* group, increased GALC expression, and glycan profiles enriched in terminal Neu5Ac but depleted in Lewis-type glycans. WT individuals exhibited Neu5Gc- and Lewis-rich glycan profiles together with IL-17-related immune signatures. Network analysis linked *Roseburia* to structured Lewis- and Neu5Gc-containing glycans and immune-related transcripts in WT individuals, whereas the *Ruminococcus torques* group was associated with terminal Neu5Ac, GALC, and galactose-containing and sulfated glycans in TLR5-deficient animals, suggesting altered mucin glycan turnover (Figure 5b-c, Supplementary Table 5).

FUT2 secretor phenotype shaped the intestinal glycan landscape with Fucα1-2Gal-containing BG-H and Le^ᵇ/ʸ^ epitopes enriched in FUT2^⁺^ pigs. FUT2 expression mirrored the glycomic phenotype alongside increased B4GALNT2 expression, supporting greater glycan complexity. FUT2^⁻/⁻^ pigs showed higher colonic MUC2 and ileal MUC4 expression, suggesting potential compensatory mucin production. Cross-omics integration linked *Bifidobacterium* enrichment across intestinal segments in FUT2^⁺^ animals, to Fucα1-2Gal-containing BG-H and Le^ᵇ/ʸ^ epitopes and IL10RB-associated immune signatures, suggesting an association between FUT2-dependent glycosylation and mucosal homeostasis (Figure S8b-c, Supplementary Table 5). Together, TLR5 impairment was associated with signatures suggestive of altered glycan processing, mucin turnover, reduced representation of Lewis-type epitopes, and altered mucosal ecology, whereas WT individuals exhibited complex glycan profiles alongside immune-related transcriptional signatures. FUT2-dependent fucosylation emerged as a major determinant of the intestinal glycan landscape, specifically regulating terminal α1,2-fucosylated glycan structures and glycan-associated commensals enrichment such as *Bifidobacterium*.

### Host TLR5 and FUT2 genotypes are associated with distinct microbial taxa under physiological conditions - an expanded cohort

Our initial glycomics approach, despite limited throughput due to batch-processing constraints, identified FUT2- and TLR5-associated glycan signatures interconnected with microbial composition and host gene expression profiles. To determine these associations with greater statistical power and scalability, we expanded the cohort using higher-throughput omics approaches. Blood samples from 101 healthy pigs were genotyped for the TLR5 SNP (CC, CT, and TT; Supplementary Table 6). H and Lewis antigen expression was inferred from quantifying FUT2 and FUT3 transcript levels in ileum (n = 87) and colon (n = 91) samples from the same individuals. FUT3 expression was consistent across tissues and individuals, whereas FUT2 showed a clear bimodal distribution in the colon, separating FUT2^⁺^ (Le^b/y^) and FUT2^⁻/⁻^ (Le^a/x^) groups (Figure S9), with a similar but less pronounced pattern in the ileum. Samples previously classified as FUT2^⁺^ or FUT2^⁻/⁻^ by glycomics and transcriptomics clustered consistently. Microbiota profiles of 190 digesta samples from the ileum (n = 92) and colon (n = 98) were assessed in relation to TLR5, FUT2, and their interaction (Supplementary Methods 1, Supplementary Information 1 and Supplementary Information 2).

Under physiological conditions, TLR5 and FUT2 showed limited effects on the overall microbiota composition based on alpha- and beta-diversity metrics (Figure 6 and Figure S10), evident in the ileum but not in the colon. The combined TLR5 × FUT2 model in ileum explained approximately 11% of microbiota composition variation (R² ≈ 0.107, p = 0.027). Given these subtle community-level differences, we used LEfSe, DESeq2, ANCOM-BC2 and IndVal to identify taxa associated with each genetic comparison.

**Figure 6.**
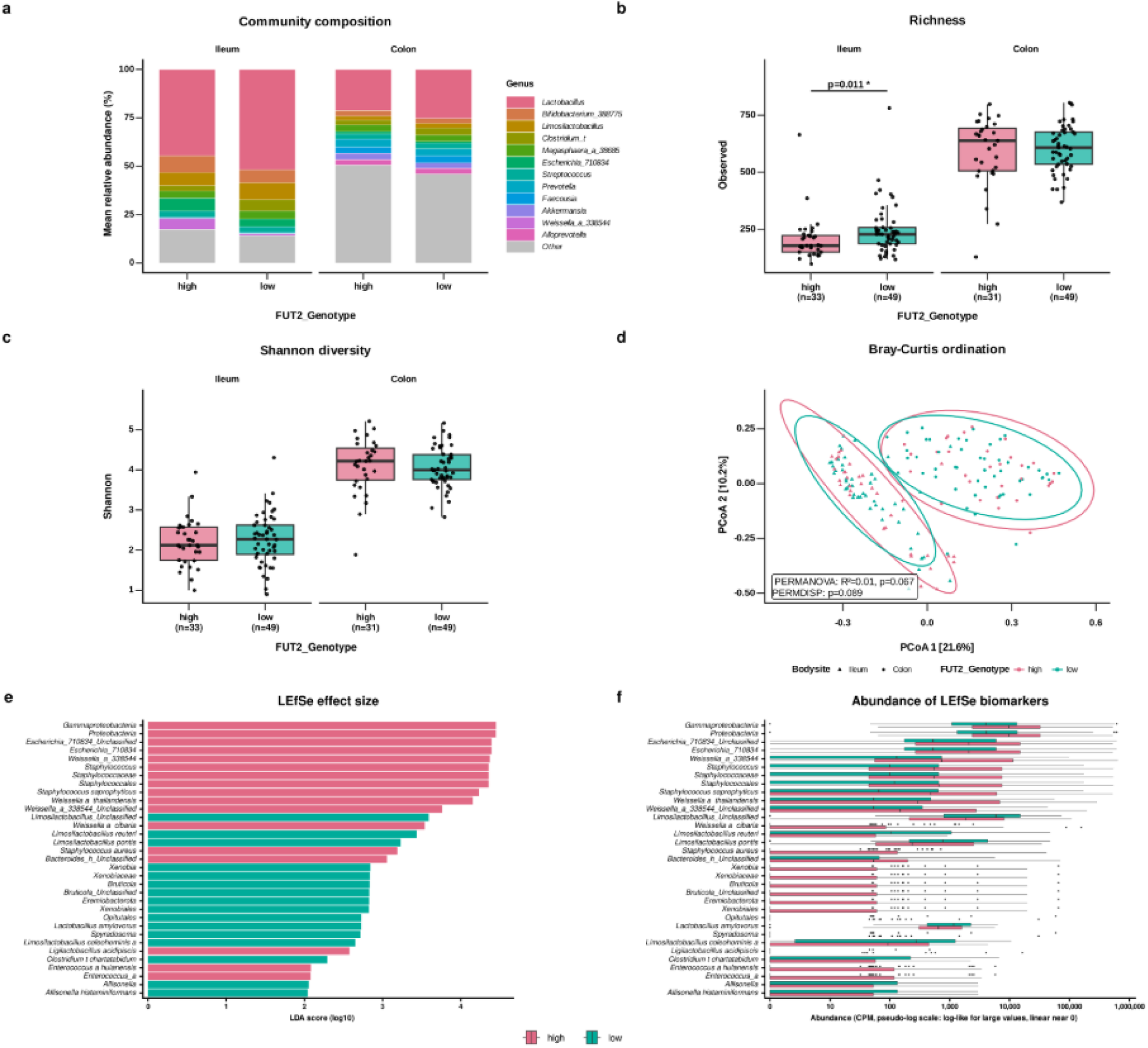
Microbial community structure and differential abundance by FUT2 status (high n = 64, low n = 98). **a** Mean relative abundance of bacterial genera by FUT2 group and intestinal site (ileum and colon); less abundant taxa are grouped as “Other”. **b** Observed richness and **c** Shannon diversity by FUT2 group and intestinal site. Points represent individual samples, and boxes show the median and interquartile range. Statistical comparisons were performed using Kruskal–Wallis and pairwise Wilcoxon tests with Benjamini–Hochberg correction. **d** Principal coordinates analysis (PCoA) based on Bray–Curtis dissimilarities, annotated with PERMANOVA (R² = 0.01, P = 0.067) and PERMDISP (P = 0.089). Colors indicate FUT2 status, and point shapes indicate intestinal site. **e** LEfSe effect sizes (LDA scores) of taxa associated with FUT2 status. **f** Abundance distributions of the corresponding LEfSe-associated taxa across FUT2 groups, expressed as counts per million (CPM) on a pseudo-logarithmic scale. Exact sample sizes, test statistics, adjusted P values, and model specifications are provided in the main report and supplementary tables.

The strongest TLR5-associated signals involved *Citrobacter*, *Klebsiella*, *Ligilactobacillus*, and *Intestinibaculum* (Figure S11, Supplementary Information 2). *Ligilactobacillus* was associated with TLR5-deficient (TT) animals in both intestinal segments, whereas *Klebsiella* and *Citrobacter* associations were most evident in the ileum and colon, respectively. The strongest FUT2-associated signals involved *Limosilactobacillus*, *Weissella*, and Staphylococcaceae (Figure 6, Supplementary Information 3). Low FUT2 (non-secretor) status was particularly associated with *Limosilactobacillus reuteri*, whereas high FUT2 (secretor) status was associated with *Weissella* and with Staphylococcaceae/*Staphylococcus*. The recurrence of these associations across taxonomic levels supports the identified FUT2-associated microbial signature.

Together, these findings identify cohort- and context-dependent microbial signatures involving mucus-interacting taxa, linking TLR5-impairment to potentially opportunistic bacteria and FUT2 status to secretor- and non-secretor-associated taxa.

### Visual Summary & Key Insights

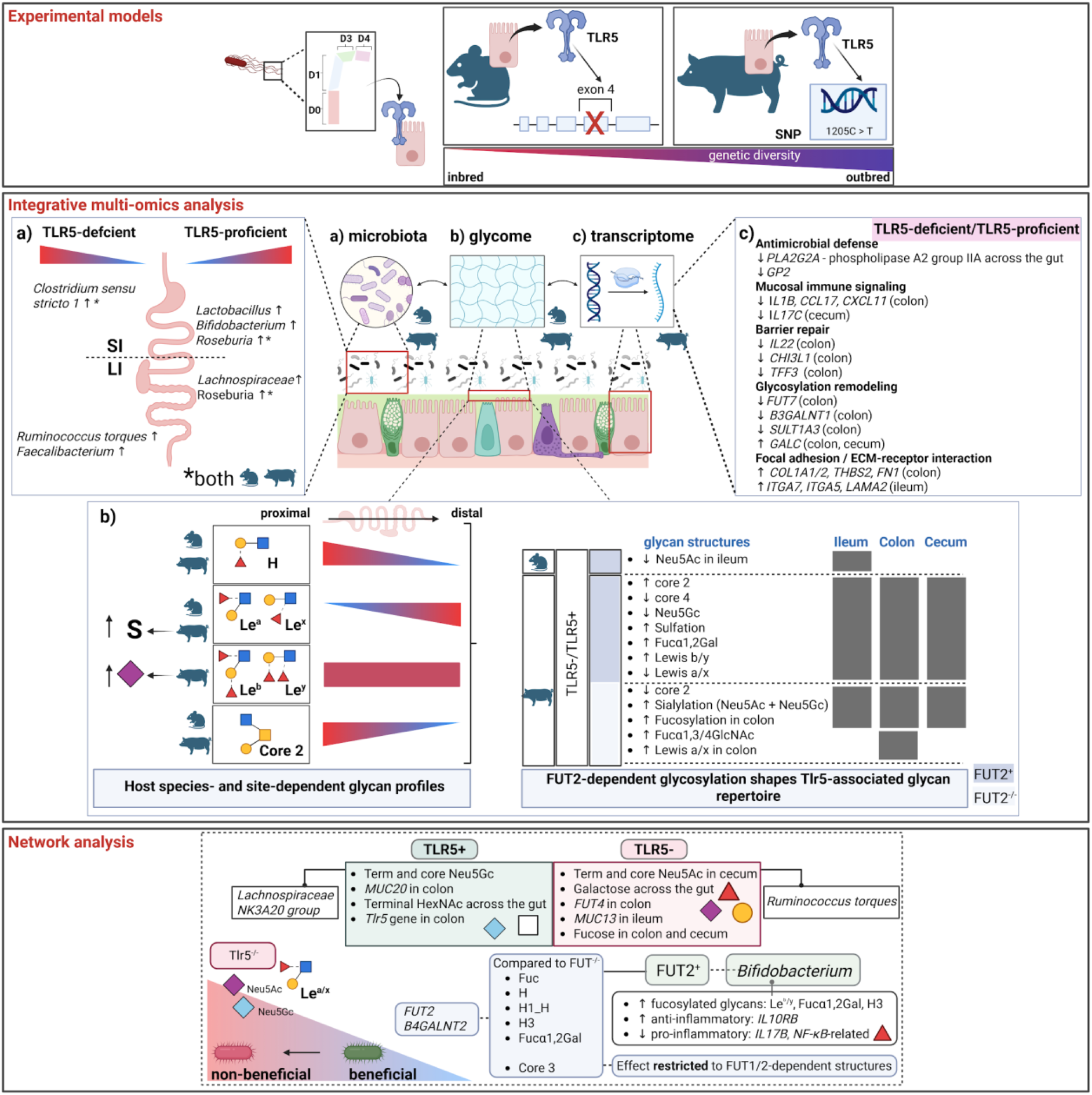

## Discussion

Intestinal homeostasis relies on coordinated interactions between host genetics, mucosal glycosylation, immune sensing, and microbiota at the mucus interface. Here, TLR5 and FUT2, acting at different biological levels, converge to shape this interface. Using novel, small-scale *O*-glycomics molecular networks, we profiled for the first time the *O*-glycan repertoires of murine and porcine TLR5 research models under physiological conditions. Our integrative network analysis further linked genotype-associated *O*-glycome variations to subtle microbial and host transcriptional signatures.

Impaired TLR5-mediated immune sensing was associated with subtle, context-dependent glycan remodeling of *O*-cores, fucosylation, sialylation, and galactose content. The genetic diversity of outbred porcine models revealed FUT2 status as a major determinant of the glycome and highlighted its interplay with TLR5 functionality. Interestingly, several TLR5-associated glycan changes showed similar tendencies between FUT2^+^ mice and pigs, including shorter glycans, lower sialylation, higher abundance of *O*-core 2 glycans, and reduced *O*-cores 1 and 4 abundances. Conversely, FUT2^⁻/⁻^ TLR5-deficient pigs displayed the opposite pattern, characterized by increased sialic acid content, reduced *O*-core 2, and increased *O*-cores 1 and 4.

Pickard et al. established a functional link between innate immune sensing and FUT2-dependent glycosylation, showing TLR stimulation induces epithelial FUT2 expression and α1,2-fucosylation through IL-23/IL-22-dependent signaling, influencing microbial metabolism and tolerance to pathogens such as *Citrobacter rodentium*. Reduced IL-22 expression in TLR5-impaired pigs and opposing TLR5-associated glycan changes between FUT2 phenotypes in our study further support this connection between innate immune sensing and FUT2-dependent glycosylation, extended to the molecular level of the intestinal mucus glycome [37].

Among the FUT2-dependent TLR5-associated alterations, changes in *O*-core structures were particularly evident. In both models, core 2 *O*-glycans predominated irrespective of TLR5 genotype, consistent with previous findings [18]. Their importance for mucosal barrier integrity is supported by C2GnT2-deficient mice exhibiting impaired barrier function and increased colitis susceptibility [38]. However, *O*-core 2 abundance generally declined toward the distal gut, alongside progressive increase in *O*-cores 1 and 4.

TLR5-associated changes in sialylation observed in both models here are particularly relevant given the established role of sialic acids in microbial binding, mucus degradation, barrier integrity and inflammation [26,39]. Consistent with reduced sialylation in FUT2-secretor TLR5-deficient mice and pigs, Xia et al. reported reduced terminal sialylation in post-weaning diarrheal piglets, accompanied by altered colonic microbiota and impaired mucus barrier integrity [18]. Importantly, while these previously reported changes occurred during overt intestinal disease, the subtle glycan remodeling detected here under physiological conditions may represent early mucosal signatures of alterations that become more pronounced upon disruption of intestinal homeostasis.

Integrative network analysis linked glycome alterations we observed to coordinated transcriptional signatures and shifts in mucus-interacting microbial taxa, despite limited global microbiota and transcriptomic changes. Notably, *Roseburia* showed a consistent tendency toward reduced abundance in TLR5-deficient animals across both species. These butyrate-producing commensals link mucus utilization with TLR5-mediated mucosal homeostasis. Silent flagellin-mediated TLR5 signaling by specific *Roseburia* species strengthens intestinal barrier function, with *R*. *intestinalis* flagellin inducing tight-junction proteins and IL-22 expression [28]. *Roseburia* species also utilize mucin-type glycans and participate in glycan cross-feeding while producing butyrate [40].

Notably, the *Ruminococcus torques* group was enriched in TLR5-deficient-associated networks in the colon and cecum and correlated with higher galactose abundance in the mucus glycomes. *R. torques* is a specialized mucin-degrading bacterium with extensive glycosidase activity, capable of utilizing mucin-derived carbohydrates, including galactose [41]. Increased mucosa-associated abundance of *R*. *torques* has been reported in Crohn’s disease and ulcerative colitis [42]. Its enrichment, alongside mucus glycan alterations potentially favoring mucin-associated metabolism, may therefore represent a genotype-associated mucosal signature early detectable under physiological conditions, before overt intestinal disease.

FUT2 status was associated with distinct glycan and microbial signatures. Our integrative network analysis linked *Bifidobacterium* enrichment in FUT2^+^ individuals to higher abundance of Le^b/y^, Fucα1,2Gal, H epitopes. This aligns with prior evidence linking FUT2-dependent glycan availability to *Bifidobacterium* enrichment [29]. Additionally, mapping microbiota-derived taxonomic ratios onto our glycan-centered 2D molecular networks revealed a higher relative abundance of inflammation-associated taxa such as *Helicobacter* and *Campylobacter*, in FUT2^-/-^ individuals, particularly in samples enriched in Neu5Ac and Neu5Gc, compared to FUT2^⁺^ animals with higher mucosal fucosylation. Previous reports linked fucosylation to protection against *Helicobacter* colonization and modulation of innate immune responses [43]. Moreover, *Campylobacter* and *Helicobacter* species both synthesize Neu5Ac and utilize host sialic acids as adhesion sites, suggesting a potential link between sialylation and pathogen colonization [44].

Previous studies identify ABO and FUT2 as host genetic determinants of gut microbiota composition [45,46]. Functional studies further demonstrate that host glycosyltransferases can shape microbial niches through glycan availability, with effects that may depend on combinations of host glycosylation genes. In pigs, ABO-dependent luminal GalNAc availability influences abundance of GalNAc-utilizing *Erysipelotrichaceae*, without a detectable contribution of FUT2 [46], whereas in humans, the combined ABO and FUT2 effects were associated with microbial GalNAc-utilization capacity [45]. However, these studies did not directly characterize the structural mucosal glycome, leaving unresolved how genetic variation translated into glycan repertoire composition and diversity. In our pigs, FUT2⁺ status was associated with increased FUT2 expression, expected differences in terminal fucosylation, and increased B4GALNT2 expression, indicating greater enzymatic potential for terminal GalNAc incorporation. Moreover, the FUT2-dependent direction of several TLR5-associated glycan alterations extends this concept beyond combinations of glycosylation genes to the interplay between glycosylation background and innate immune sensing. These findings demonstrate the value of directly resolving the mucosal glycome as an intermediate layer through which multiple host genetic determinants may shape the mucosal microbial environment.

Host genotype-associated microbial taxa differed between cohorts, while interactions with the mucus environment were shared among several taxa. This suggests that genotype-associated glycan remodeling may influence mucosal ecological niches rather than determine a fixed microbial composition. In the expanded cohort, host genotype-associated microbiota differences were more pronounced in the ileum than the colon, possibly due to greater resilience of the denser, more diverse colonic microbiome. TLR5-associated taxa included potentially opportunistic Enterobacteriaceae, notably *Citrobacter* and *Klebsiella*. Impaired innate flagellin sensing through loss of TLR5 and NLRC4 in mice lacking adaptive immunity increased susceptibility to non-flagellated *Citrobacter rodentium* infection, suggesting an indirect contribution of flagellin sensing to colonization resistance [47]. *Ligilactobacillus*, associated with the TLR5-impairment in porcine ileum and colon, was also prominent in our independent Villin-Cre TLR5-deficient mouse dataset (unpublished data), suggesting recurrence of this association across distinct TLR5-deficient host models.

Among FUT2-associated taxa, *Limosilactobacillus reuteri,* a mucus-adherent species whose strong adhesion to porcine intestinal mucus has been demonstrated experimentally [48], was detected exclusively in both the ileum and colon of FUT2^⁻/⁻^ animals. This suggests that FUT2-dependent mucus glycome remodeling could alter the mucosal niche for mucus-adherent bacteria. Such enrichment is not necessarily detrimental, as microbial effects are context-dependent and occurred here under physiological conditions. These findings underscore that glycome-microbiota associations are shaped by combinatorial and context-dependent host genetics. We highlight how TLR5-mediated immune sensing and FUT2-dependent glycosylation converge at the host-microbiota interface, emphasizing the value of outbred models for capturing genetic diversity and interactions between host determinants. Genotype-associated glycan, microbial, and transcriptional signatures under physiological conditions may reflect early predictive changes in the mucus interface that become more pronounced upon disruption of intestinal homeostasis.

## Materials and methods

### Ethics statement

Murine and porcine tissue, mucus and digesta samples were collected from different intestinal segments in accordance with the Basel Declaration and institutional and national guidelines for animal care and use. Protocols were approved by the Local State Office for Health and Social Affairs “Landesamt für Gesundheit und Soziales, Berlin” (LaGeSo Reg. Nr. T0284/15 and StN 014/22).

### Animals

TLR5^⁺/⁻^ mice (C57BL/6-congenic background; Jackson Laboratory B6(Cg)*Tlr5*^tm1.2Gewr>/J^, strain 028909) were bred to generate TLR5^⁺/⁺^ and TLR5^⁻/⁻^ animals and genotyped according to established Jackson Laboratory protocols.

German Landrace piglets (BHZP; Germany) carrying the TLR5 loss-of-function SNP C1205T were provided by the Institute of Animal Nutrition, Freie Universität Berlin, and genotyped as described [49, 50]. Animals with the TT genotype were classified as TLR5-deficient (TLR5-d), CC as TLR5-proficient (wild type), and CT as heterozygous. Only homozygous animals were included in glycomic and integrative multi-omics analyses, whereas the expanded cohort also included heterozygous individuals. Piglets were anesthetized intramuscularly with ketamine-hydrochloride (20 mg/kg BW; 100 mg/mL, Ursotamin®, Serumwerk Bernburg AG, Germany) and azaperone (2 mg/kg BW; 40 mg/mL, Stresnil®, Elanco GmbH, Germany) and euthanized by intracardial injection of 3 mL T61 (Hoechst Veterinär, Germany), containing tetracainhydrochloride (5 mg/mL), mebezonium iodide (50 mg/mL), and embutramide (200 mg/mL).

### Preparation of mucus, tissue and digesta samples

Scraped mucus samples for glycomics analysis were collected from the ileum, colon, and cecum of 6–8-week-old piglets and 8-week-old mice. In pigs, adjacent tissue samples were collected for bulk RNA sequencing and RT-qPCR. Intestinal segments were excised, cleared of luminal content, and washed with ice-cold sterile PBS (pH 7.4; Ref 10010023, Gibco™, Paisley, UK) prior to opening. Digesta from corresponding sampling sites were collected in cryotubes. Mucus was gently scraped from the tissue surface and transferred into cryotubes (Ref: 430489, Corning, Reynosa, Mexico), while adjacent tissue samples were preserved in RNAlater (Ref: AM7021, Thermo Fisher, USA). All samples were snap-frozen in liquid nitrogen and stored at −80 °C until further processing.

### *O*-glycan sample preparation

Intestinal mucus samples were reduced and alkylated, and detergent was added to disrupt the mucus hydrogel. An equal volume of buffer (4% SDS, 100 mM Tris-HCl pH 8, 1 mM EDTA, 150 mM NaCl, 20 mM DTT and 80 mM CAA) was added to the mucus and heated at 95 °C for 10 min. After cooling, samples were incubated with 25 U benzonase for 15 min at room temperature. A total of 160 µL of diluted mucus was used for protein extraction following an SP3 protocol [51]. Proteins were precipitated in 70% acetonitrile and incubated with 5 µL of a 1:1 mixture of 50 mg/mL magnetic SpeedBeads (Cytiva, GE 45152105050250 and 65152105050250) for 20 min under shaking to allow immobilization. Beads were washed twice with 70% ethanol and once with 100% acetonitrile on a magnetic rack. *O*-glycans were released by reductive β-elimination [16]. After removal of acetonitrile and brief air-drying, beads were resuspended in 160 µL H₂O and incubated with 20 µL 5 M NaBH₄ and 20 µL 0.5 mM NaOH at 50 °C for 16 h. The reaction was quenched with 20 µL acetic acid and desalted using 400 mg Dowex 50WX8 cation exchange resin (Sigma-Aldrich, USA), preconditioned with 1 mL 1 M HCl, followed by 1 mL MeOH and 1 mL H₂O. Glycans were loaded onto the resin and eluted twice with 500 µL H₂O. *O*-glycans were further enriched using a 50 mg Hypercarb SPE cartridge (Thermo Fisher). Samples were washed three times with 1 mL H₂O containing 0.1% TFA and eluted with four fractions of 100 µL 50% ACN containing 0.1% TFA. Eluates were dried using a SpeedVac.

### *O*-glycan analysis by _PGC_LC-MS/MS

*O*-glycans were analyzed using a porous graphitized carbon (PGC) stationary phase. _PGC_LC-MS/MS was performed on a SYNAPT G2-Si mass spectrometer (Waters, Manchester, UK) equipped with an Acquity UPLC system. Released *O*-glycans were dissolved in 40 µL H₂O, and 5 µL were injected. *O*-glycan alditols were separated at room temperature on a 100 × 2.1 mm I.D. PGC column with 5 µm particle size (Hypercarb, Thermo Scientific, USA). Glycans were eluted using a linear gradient of 0–40% acetonitrile (ACN) in 10 mM NH₄HCO₃ over 40 min at a flow rate of 150 µL/min. Glycan alditols were ionized in negative electrospray ionization (ESI) mode with a capillary voltage of 2.2 kV and a source temperature of 150 °C. The mass range was set to *m*/z 50–3500. Collision-induced dissociation (CID) was performed using collision energy ramps dependent on the precursor ion *m*/z (15–120 eV). Data acquisition was carried out using MassLynx software (version 2.0.7, Waters).

### *O*-glycan data processing and molecular network

*O*-glycan structures were manually assigned from MS/MS spectra using GlycoWorkBench 2.1 [52]. LC-MS/MS data were processed using MZmine 2 [53] and exported as MGF files for molecular networks. To avoid bias introduced by differences in fucosylation, data from FUT2^-/-^ and FUT2^+^ pigs were analyzed separately. The networks were constructed based on 45 glycans from the FUT2^-/-^ group (≥3% cumulative peak area) and 75 glycans from the FUT2^+^ (≥1%), which represented the main determinants of the intestinal mucus *O*-glycan profiles (Supplementary Table 1). Molecular networks of porcine mucus *O*-glycans were generated using MetGem (version 1.2.2) [54]. The t-distributed stochastic neighbor embedding (t-SNE) algorithm was used to project PGC-LC-MS/MS data into two-dimensional space. MS/MS spectra were compared pairwise based on fragment ions and neutral losses, and similarity was quantified using a cosine score. In the resulting 2D networks, each node represents an *O*-glycan, and edge thickness corresponds to the cosine similarity between spectra. As glycan regiochemistry is seized by low-intensity cross-ring fragments, low filtering parameters were applied to enable clustering based on sub-structural motifs. The similarity threshold was set to a minimum cosine score of 0.55 with at least 4 matched peaks, and the mass tolerance was set to *m*/z 0.02.

### 16S amplicon sequencing and bioinformatic processing

For mouse-derived samples, the V4 region of the 16S rRNA gene was amplified using primers 515F (GTGCCAGCMGCCGCGGTAA) and 806R (GGACTACHVGGGTWTCTAAT), generating an amplicon of approximately 251 bp and were sequenced on an Illumina® NovaSeq 6000 platform (PE250). Pig intestinal content DNA was amplified at V3-V4 region by 341F (a mixture of CCTACGGGDGGCWGCAG and CCTAYGGGGYGCWGCAG) and 806R (GACTACNVGGGTMTCTAATCC), generating an amplicon of approximately 460 bp (423–467 bp) and was sequenced on an Illumina® NextSeq™ platform (600 cycles).

Raw sequences were quality-checked using FASTQC [55]. Amplicon sequence variants (ASVs) were inferred using DADA2 (v1.18.0) [56] in R v4.0.3. Forward and reverse reads were trimmed (200,180 mouse and 260, 210 pig) and filtered based on quality profiles. Filtered reads were then dereplicated, merged, and screened for chimeras. Taxonomic assignment was performed using the SILVA database (v138.1) [57] with the RDP naïve Bayesian classifier [58]. The final dataset comprised ASVs assigned at least to the family level. Mitochondrial and chloroplast sequences were removed. To control differences in sequencing depth, read counts were rarefied to the minimum sample size. Counts were then converted to relative abundance. Taxonomic assignments, abundance tables, and sample metadata were integrated into a single object using the Phyloseq package (v1.34.0) [59].

### Microbial community diversity and composition analysis

Alpha diversity was assessed using the Chao1 index for richness estimation, the Shannon index for diversity, and the inverse Simpson index for evenness. Differences between genotype groups in alpha diversity and genus-level relative abundance were evaluated using the Mann–Whitney test, with false discovery rate (FDR) correction applied to genus-level results using the R package rstatix [60]. Beta diversity was calculated based on Bray–Curtis dissimilarity [61]. Permutational multivariate analysis of variance (PERMANOVA) was performed using the adonis2 function in the vegan package (v2.6-4) [62]. Unconstrained Principal Coordinates Analysis (PCoA) was used to ordinate samples based on intra-sample distances and to visualize multidimensional relationships. Intra-group variability was assessed by calculating the distance to centroid using the vegan package [62]. Differential abundance analysis was conducted on ASVs agglomerated at the genus level. All analyses and visualizations were performed in R v4.0.3, and plots were generated using ggplot2 (v3.4.3) [63].

### Multi-omics integration analysis

For integration of transcriptomic, glycomic, and microbiota data, a subset of genes related to inflammatory processes and mucosal function was selected based on previous research findings related to our model and mucus-associated gene sets, in order to reduce the dimensionality of the dataset (Supplementary Table 7). To enable analysis across intestinal subsegments (ileum, cecum, and colon), all data types were transformed and z-score scaled. The different data spaces were integrated using the mixOmics R/Bioconductor package v6.28.0 [64] through the supervised DIABLO framework. This multi-omics approach is based on Projection to latent structures and extends sparse generalized canonical correlation analysis (sGCCA) to identify key features and discriminate between groups using latent components [65]. Component-based representations were generated using scatter plots for each data space, as well as combined projections using the first component of the RNA and microbiota datasets. Scatter plots, bar plots, and circos plots were generated in R v4.3.

### Transcriptomic dataset generation and bioinformatic analysis

Total RNA was extracted from ileum, colon, and cecum tissues using TRIzol Reagent (Invitrogen, Thermo Fisher Scientific) according to the manufacturer’s instructions. RNA integrity was assessed using Bioanalyzer, and only high-quality RNA samples were used for library preparation. Messenger RNA was enriched using poly-T oligo-attached magnetic beads, fragmented, and reverse-transcribed into first-strand cDNA using random hexamer primers. Libraries were prepared by end repair, A-tailing, adapter ligation, size selection, PCR amplification, and purification. Library quality and concentration were evaluated before sequencing. Libraries were sequenced by Novogene (Novogene GmbH, Munich, Germany) on an Illumina NovaSeq X Plus platform using paired-end 150-bp reads (PE150), generating approximately 9 Gb of raw sequence data per sample. Raw reads were processed using fastp to remove adapter-containing reads, reads containing more than 10% undetermined bases (N), and low-quality reads. Sequence quality was evaluated using base-error rates, Q20 and Q30 scores, and GC-content distributions. Clean reads were aligned to the Sus scrofa reference genome assembly Sscrofa11.1 (NCBI accession GCF_000003025.6) using HISAT2 [66]. Gene-level read counts were generated from the resulting alignments using featureCounts, and gene expression levels were additionally calculated as fragments per kilobase of transcript per million mapped fragments (FPKM).

Differential gene-expression analysis was performed using DESeq2 on raw gene-level read counts [67]. DESeq2 normalization accounted for differences in library size, followed by dispersion estimation and negative-binomial model fitting. Genes with an absolute log2 fold change of at least 1 and a Benjamini–Hochberg-adjusted *P*-value ≤ 0.05 were considered differentially expressed. Gene Ontology (GO) and Kyoto Encyclopedia of Genes and Genomes (KEGG) enrichment analyses were performed using clusterProfiler to identify significantly enriched biological processes, molecular functions, cellular components, and signaling pathways among differentially expressed genes [68].

### Fucosyltransferase enzymes expression profile

Total RNA was extracted from 15 mg of ileum and colon tissue using the NucleoSpin RNA Plus Kit (Macherey–Nagel GmbH & Co. KG, Düren, Germany) according to the manufacturer’s instructions. RNA quality and concentration were assessed using the Agilent RNA 6000 Nano Kit on an Agilent 2100 Bioanalyzer (Agilent Technologies, Waldbronn, Germany). First-strand complementary DNA (cDNA) was synthesized from total RNA using the SuperScript III First-Strand cDNA Synthesis System (Invitrogen, Thermo Fisher Scientific) on a SureCycler 8800 Thermal Cycler (Agilent Technologies, Waldbronn, Germany). Quantitative real-time PCR (qPCR) was performed using the Brilliant II SYBR Green QPCR Master Mix with Low ROX (Agilent Technologies, Waldbronn, Germany) on a qTOWER3 (Analytik Jena GmbH, Germany) and AriaMX Real-Time PCR system (Agilent Technologies, Waldbronn, Germany). Gene expression analysis was conducted for FUT2, FUT3, FUT7, and FUT10. Expression levels were normalized to the reference genes of succinate dehydrogenase subunit A (SDHA), ribosomal protein L13 (RPL13), and β2-microglobulin (β2M). Relative expression was calculated using the ΔΔCt method. Primer sequences are provided in Supplementary Table 8.

## Data availability

All raw sequence data are deposited and available online at SRA with an accession number PRJNA1520069 Microbiome and Transcriptome. The glycomics raw data generated in this study and the corresponding identification results have been deposited to the GlycoPOST repository [69], under the identifiers GPST000762.1 (Mouse glycomics) and GPST000763.0 (Pig glycomics).

## Acknowledgment

We thank Dr. vet. med. Johannes Schulze Holthausen, Dr. Beatriz Martinez Vallespin, Marita Eitinger and Jinhua Lai (Institute of Animal Nutrition, Freie Universität Berlin) for their support with the animal trial, sample collection, and gene expression analyses.

## Author contributions

MF and KP directed the research. MF, KP, FG and LB designed the research and contributed to its conceptualization. MF, KP, TS, SKFS, JZ, FG and LB supervised the study. FG, LB, JNMM, TRL, ŁMG, EMS and VHJD conducted the sample preparation. FG, LB, JNMM, TRL, ŁMG, EMS and VHJD contributed to the acquisition of experimental data. FG, LB, JNMM, TRL, ŁMG, EMS and VHJD analyzed data and interpreted the results. All authors contributed to the writing, review, and editing of the manuscript and approved the final version.

