## Supplementary Figures for "Slimy different: mucin-type *O*-glycosylation mapping in TLR5-impaired mice and pigs - fresh perspectives on intestinal homeostasis"

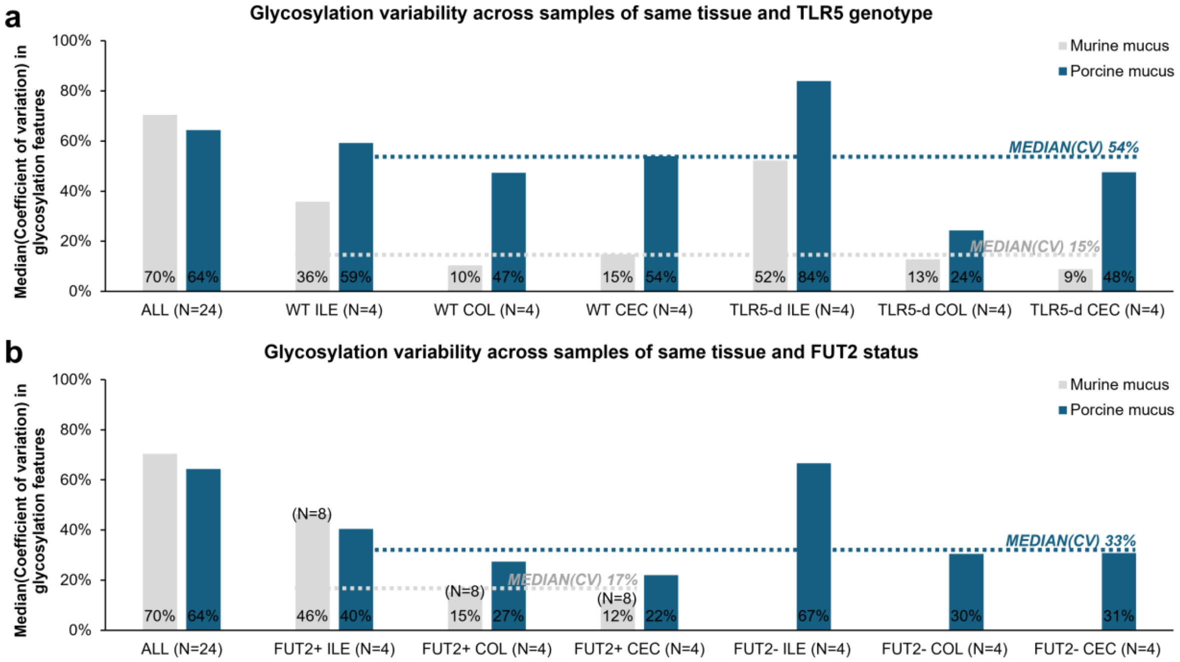


**Figure S1: Variability of glycosylation features in murine and porcine intestinal mucus.** Glycosylation variability is expressed as the median coefficient of variation between samples of **a** same tissue and TLR5 genotype and **b** same tissue and FUT2 status. The coefficients of variation were calculated on the following list of glycosylation features, in average number per glycan: monosaccharide units, core 1, core 2, core 3, core 4, Neu5Ac, Neu5Gc, Fucose, Fucα1-2Gal, Fucα1-3/4GlcNAc, Sulfate, (S)Gal, (S)GlcNAc, blood group epitopes H, A, B, Lewis a/x, Lewis b/y, GlcNAcα1-4 capping and Sda antigen. WT: wild type; TLR5: Toll-like receptor 5; ILE: ileum; CO: colon; CE: cecum.

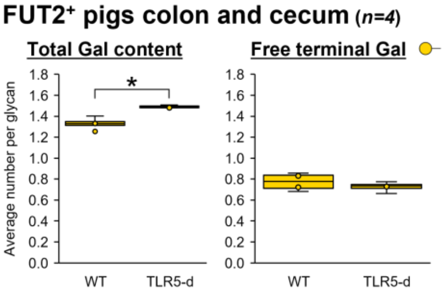


**Figure S2: Galactose contents in *O*-glycans from distal regions of the intestine, in WT and TLR5-deficient $FUT2^+$ porcine mucus.** Relative abundance of glycan galactose contents and accessible galactose (no capping with Fuc or HexNAc) in $FUT2^+$ porcine mucus, shown as the average number per glycan. t-test paired was applied between TLR5 genotypes (with FDR correction *adj.$p \leq 0.05$; ** adj. $p \leq 0.01$; *** adj. $p \leq 0.001$). All assigned structures with their corresponding relative peak areas are listed in Supplementary Table 1.

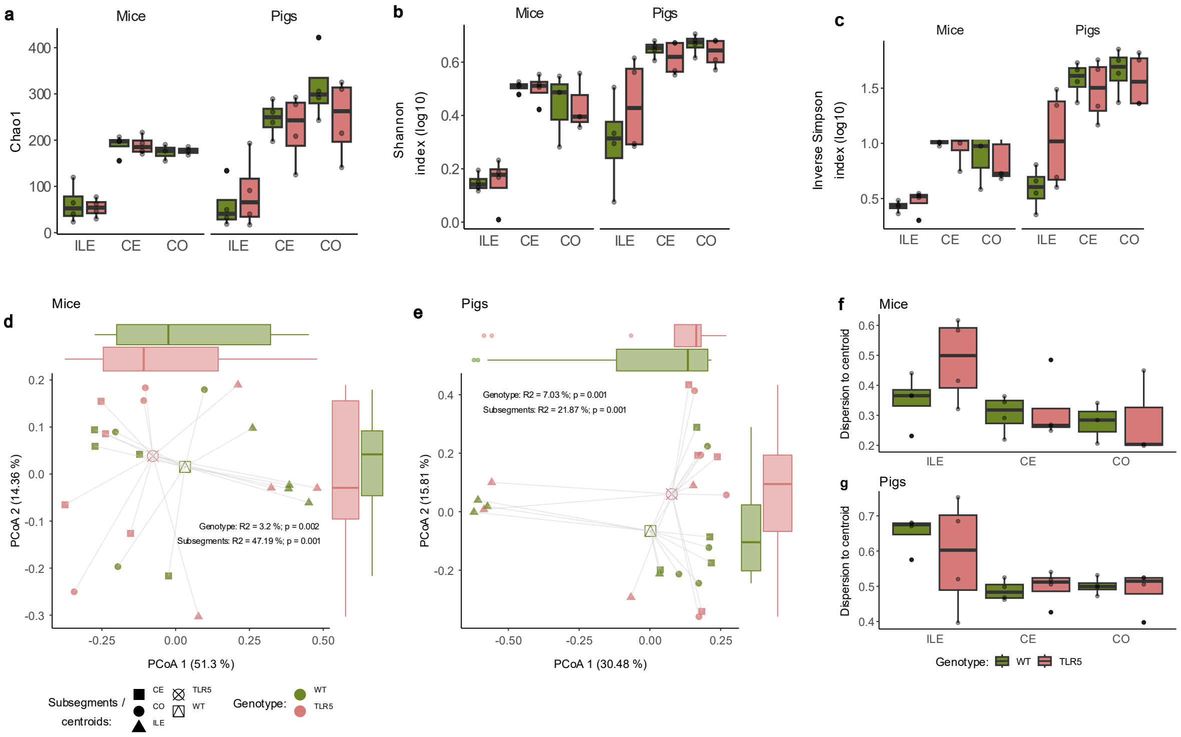


**Figure S3: Exploration of microbial diversity and composition from different subsegments between mice and pigs with and without TLR5 genotype. a-c** Alpha diversity comparisons between the wild type and TLR5 in mice (left) and pigs (right) per subsegment**. d-e** Beta diversity estimated with Bray Curtis and evaluated with PERMANOVA analysis, $R^2$ represents the variability explained by the genotype or subsegments in percentage and $p$ represents the significance. Ellipses represent the 45% confidence interval of the samples. Boxplots represent the distribution of beta diversity within the wild type and TLR5 groups. **f-g** Intra-genotype variability measured as the dispersion of the samples around the genotype’s centroid (mean) of Bray Curtis dissimilarity per subsegment. WT: wild type; TLR5: Toll-like receptor 5; ILE: ileum; CO: colon; CE: cecum.

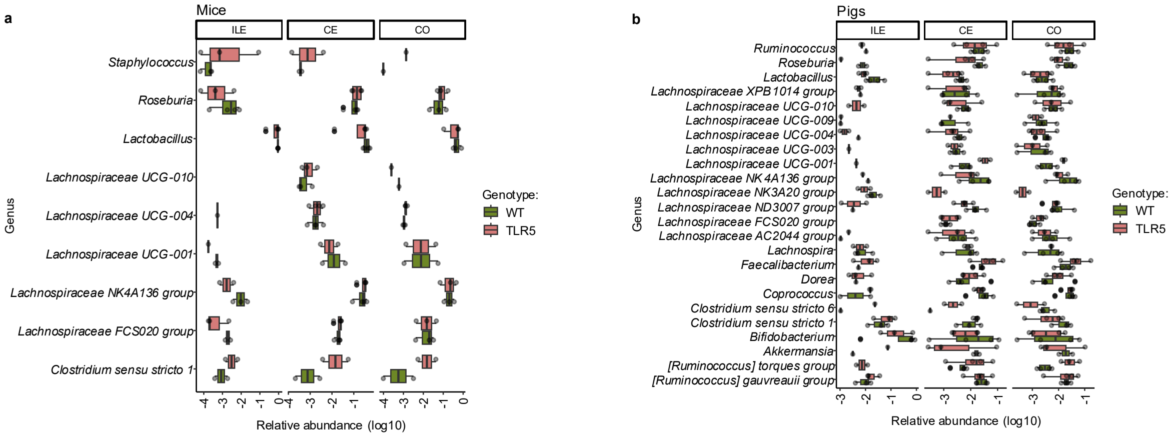


**Figure S4: Abundance patterns between mice and pigs with and without TLR5 genotype per subsegment.** **a** and **b** Comparisons of relative abundance at Genus level between wild type and TLR5 mice (left) and pigs (right) per subsegment. The x-axis represents the relative abundance expressed in logarithmic 10 transformations, and the y-axis represents the genus previously related to mucin glycans. WT: wild type; TLR5: Toll-like receptor 5; ILE: ileum; CE: cecum; CO: colon.

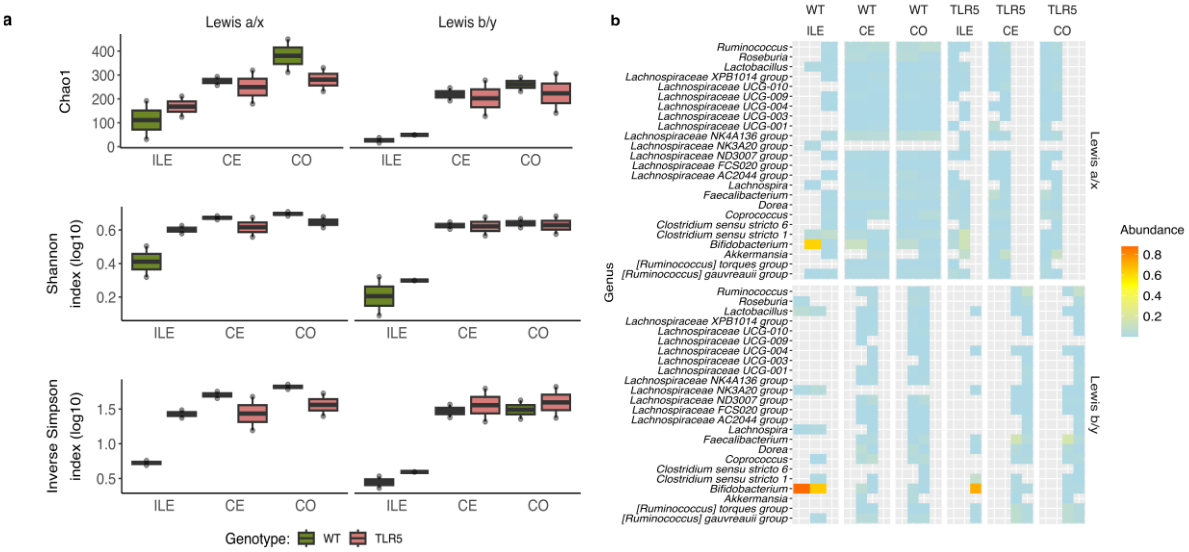



**Figure S5: Comparisons of alpha diversity and abundance patterns between pigs with and without TLR5 genotype per subsegment.** **a** Comparisons of the alpha diversity represented per Lewis groups and subsegments. Each dot represents an individual sample. **b** Relative abundance at genus level per genotype, subsegments, and Lewis groups. Abundance is represented by logarithmic 10 transformation values for visualization. WT: wild type; TLR5: Toll-like receptor 5; ILE: ileum; CO: colon; CE: cecum.

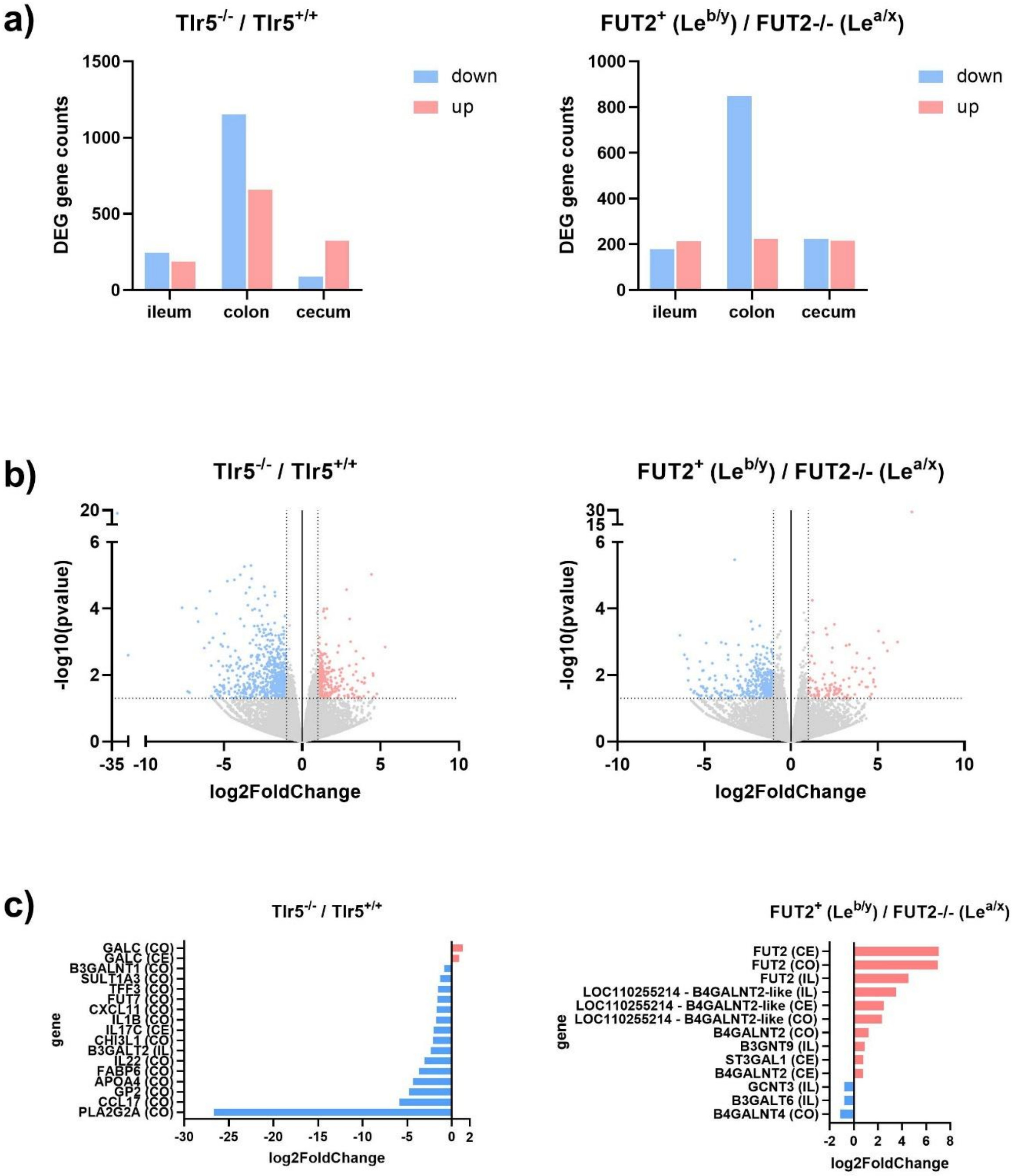


**Figure S6: Transcriptomic alterations associated with TLR5 functionality and FUT2 secretor status across porcine intestinal tissues.** **a** Number of differentially expressed genes (DEGs; raw $P < 0.05$) in the ileum, colon, and cecum comparing TLR5-deficient versus TLR5-proficient animals (left) and $FUT2^{+}$ ($Le^{b/y}$) versus $FUT2^{-}$ ($Le^{a/x}$) animals (right). Upregulated and downregulated genes are shown separately. **b** Volcano plots of differential gene expression in the colon for both comparisons. Vertical dashed lines indicate the $\log_2$ fold-change threshold, and the horizontal dashed line indicates the nominal significance threshold ($P < 0.05$). **c** Genes showing the largest expression changes for the TLR5 (left) and FUT2 (right) comparisons, ranked by $\log_2$ fold change. Shown are the most prominent differentially expressed genes, including FDR-significant genes and selected nominally significant candidates.

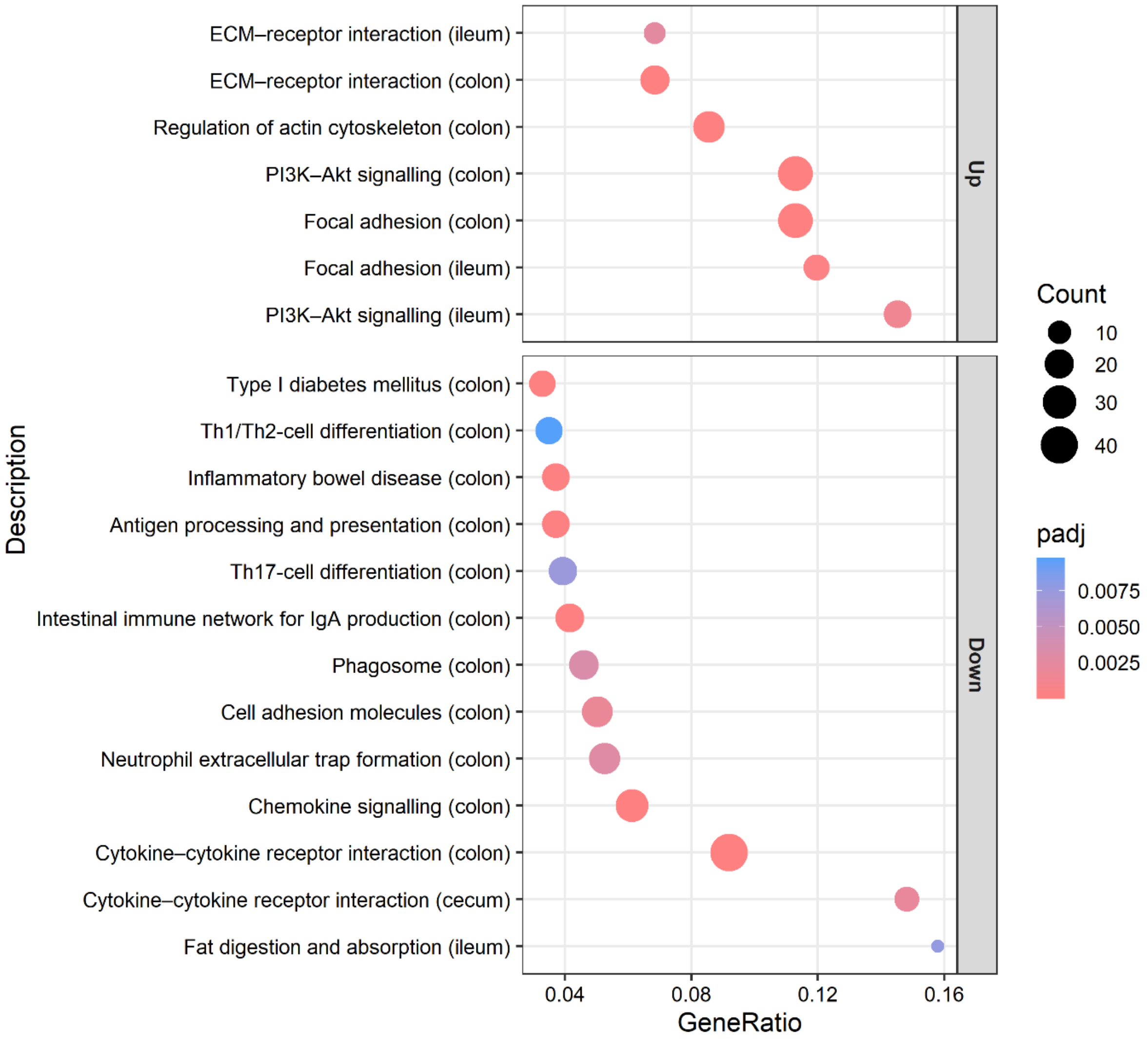


**Figure S7: KEGG pathway enrichment analysis of transcriptomic changes associated with TLR5 functionality across porcine intestinal tissues.** Differentially expressed genes were subjected to KEGG pathway enrichment analysis separately for upregulated and downregulated genes in the ileum, colon, and cecum. Dots represent selected significantly enriched pathways (adjusted $P < 0.05$). The x-axis indicates the gene ratio (proportion of differentially expressed genes assigned to the pathway), dot size represents the number of genes contributing to the enrichment, and dot color indicates the adjusted P value (FDR). Pathways are grouped according to enrichment among upregulated (top) and downregulated (bottom) genes.

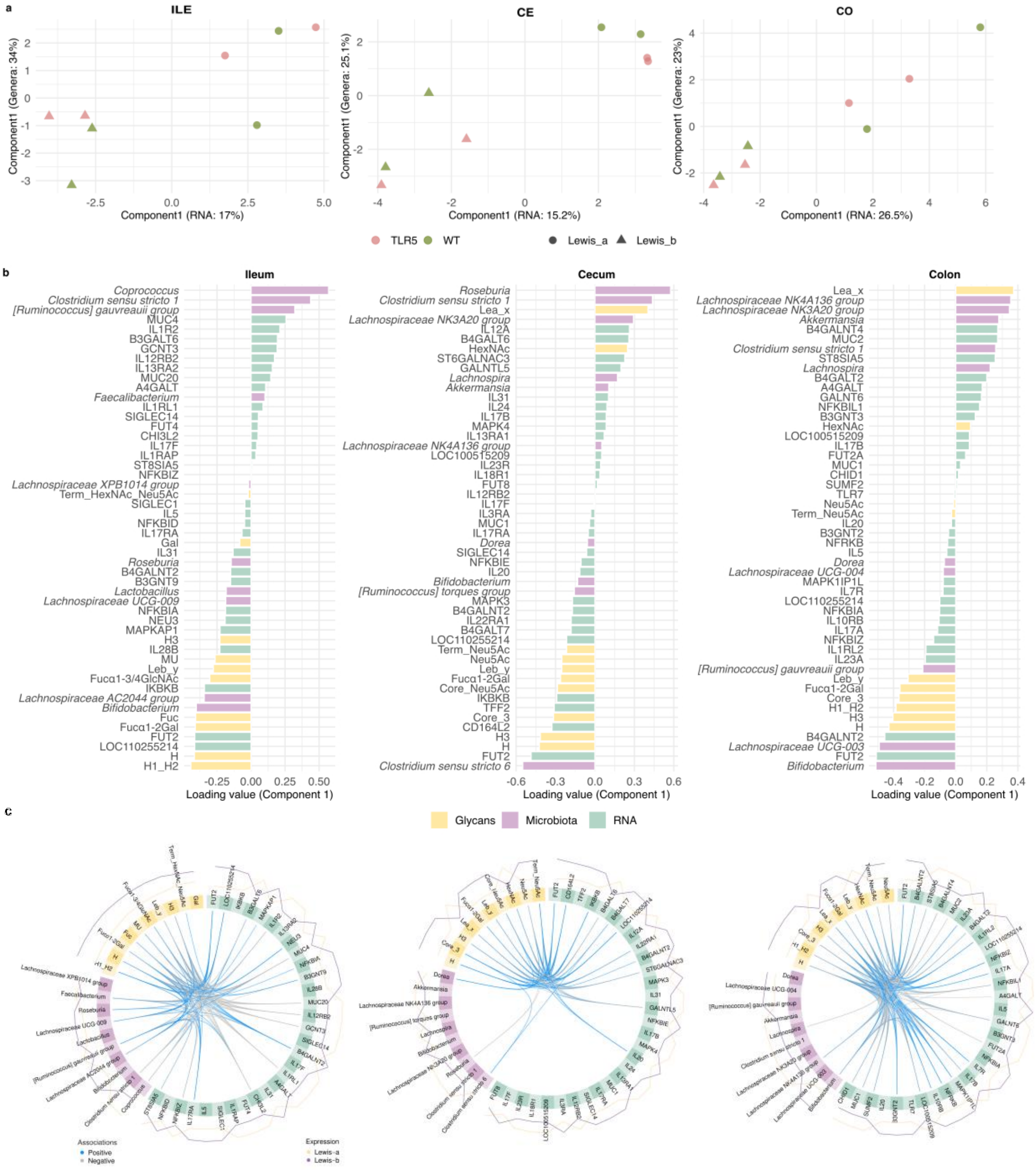


**Figure S8: Feature associations supervised per Lewis groups and evaluated per segment. a** Scatterplots represent the component 1 of the RNA data on the x-axis and the component 1 of the microbiota at the genus level. In the ileum, cecum and colon the Lewis-a group was better observed at the right of the component 1 of the RNA but not define discrimination on the microbiota at the genus level on the y-axis. **b** Barplots of the multi-data variables per segment showing the loading values (x-axis) of the component 1 after the partial least squares discriminant analysis. The variables represent those that are greatly discriminant after the multi-data analysis and could better characterised the Lewis-a and Lewis-b groups. In each segment the variables that could better discriminate the Lewis-a group are in the positive x-axis (positive loadings scores), whereas for the Lewis-b group, the variables that better discriminate this group are in the negative x-axis (negative loadings scores). **c** Circos plots showing pearson associations between the multiple-variables within each feature-data (RNA, microbiota at genus level and RNA) with a rho > 0.75. The color, yellow, purple and green correspond to the variables glycans, microbiota at the genus level and the RNA respectively, that better discriminate the component 1 (see b). The inner blue lines represent the positive associations and the gray lines correspond to the negative associations. Each line corresponds to the association with two variables. The outer lines represent the average per variable per group of study (Lewis-a in yellow and Lewis-b in purple). This means, that the further the line is from the center of the circle, the higher the average of that variable in that group. C1: Component one; C2: component two; WT: wild type pigs; ILE: Ileum; CE: Cecum; CO: Colon.

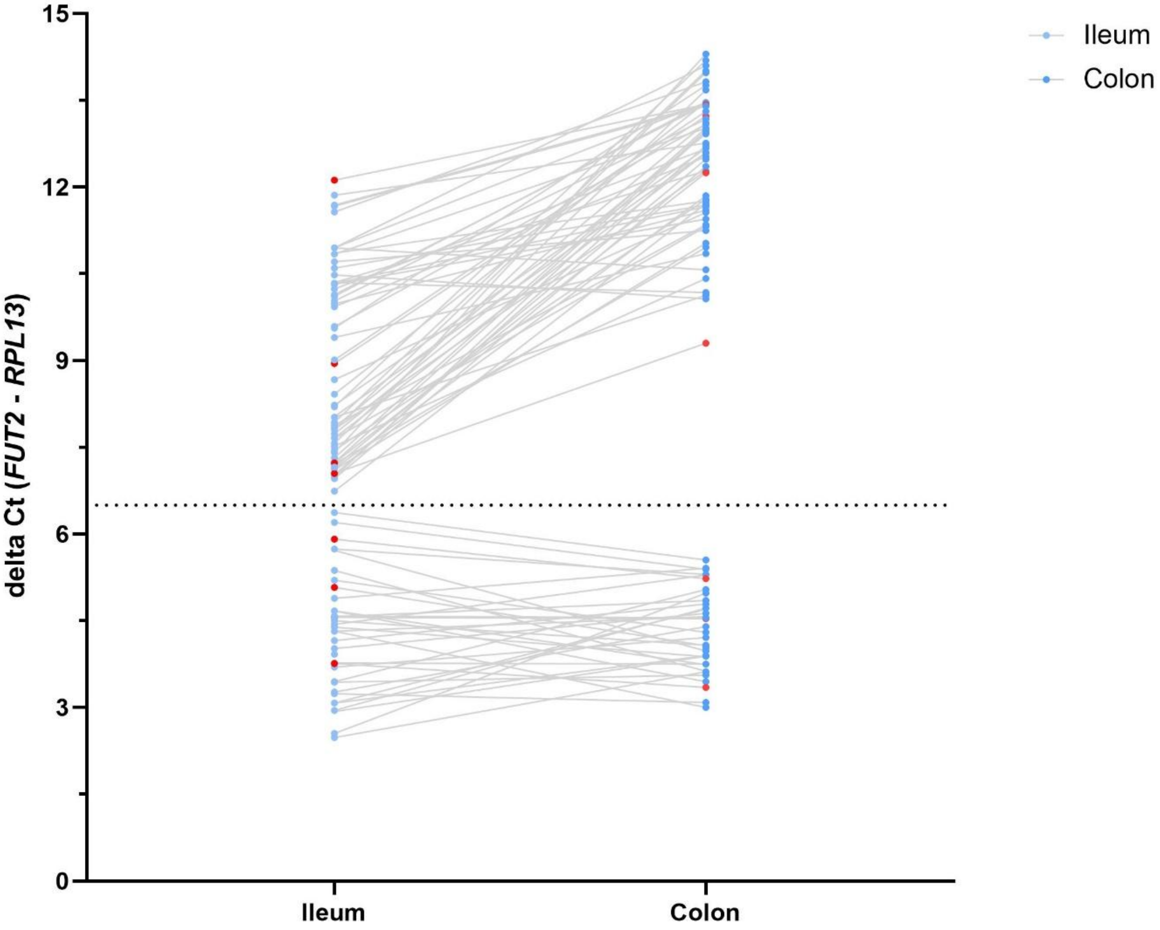


**Figure S9**: **FUT2 expression across ileum and colon in an expanded porcine cohort.** FUT2 expression was quantified by RT-qPCR in paired ileum and colon samples from 94 piglets and normalized to RPL13 expression (ΔCt). Paired samples from the same individual are connected by grey lines. The bimodal distribution of FUT2 expression corresponds to the two Lewis phenotypes, with high FUT2 expression identifying $FUT2^{+}$ ($Le^{b/y}$) animals and low or absent expression identifying $FUT2^{-}$ ($Le^{a/x}$) animals. Red symbols indicate animals included in the glycomic analyses, for which Lewis phenotypes were confirmed by glycan profiling.

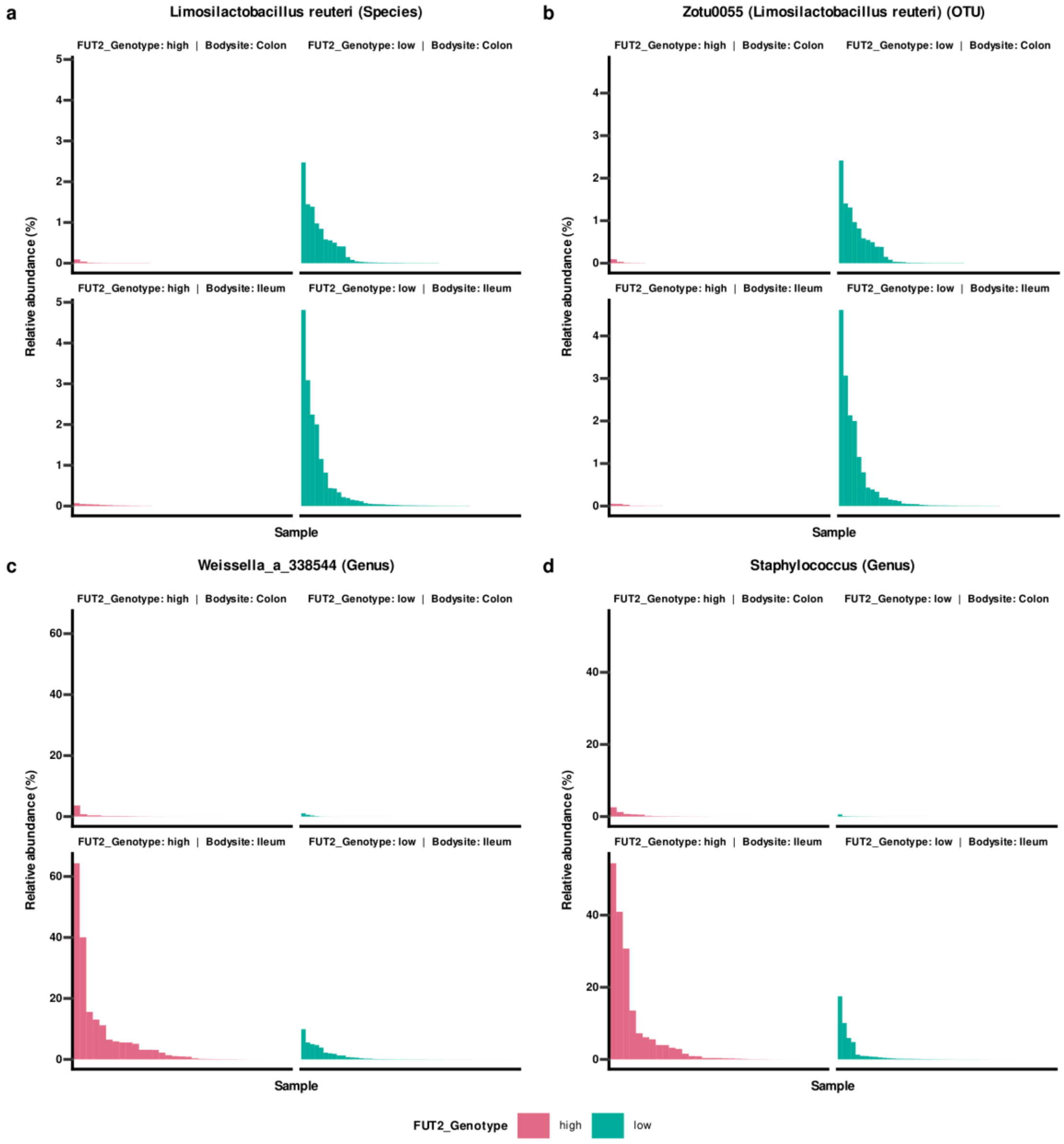



**Figure S10. Relative abundance of selected FUT2-associated bacterial taxa across intestinal compartments.** Relative abundances of selected taxa identified by differential-abundance analyses are shown for FUT2-high (pink) and FUT2-low (teal) animals, stratified by intestinal site (colon and ileum). **a** *Limosilactobacillus reuteri* (species), **b** Zotu0055 (*Limosilactobacillus reuteri*, OTU), **c** *Weissella*_a_338544 (genus), and **d** *Staphylococcus* (genus). Each bar represents an individual sample, with samples ordered by decreasing relative abundance within each FUT2 group and intestinal compartment. Relative abundances are expressed as percentages

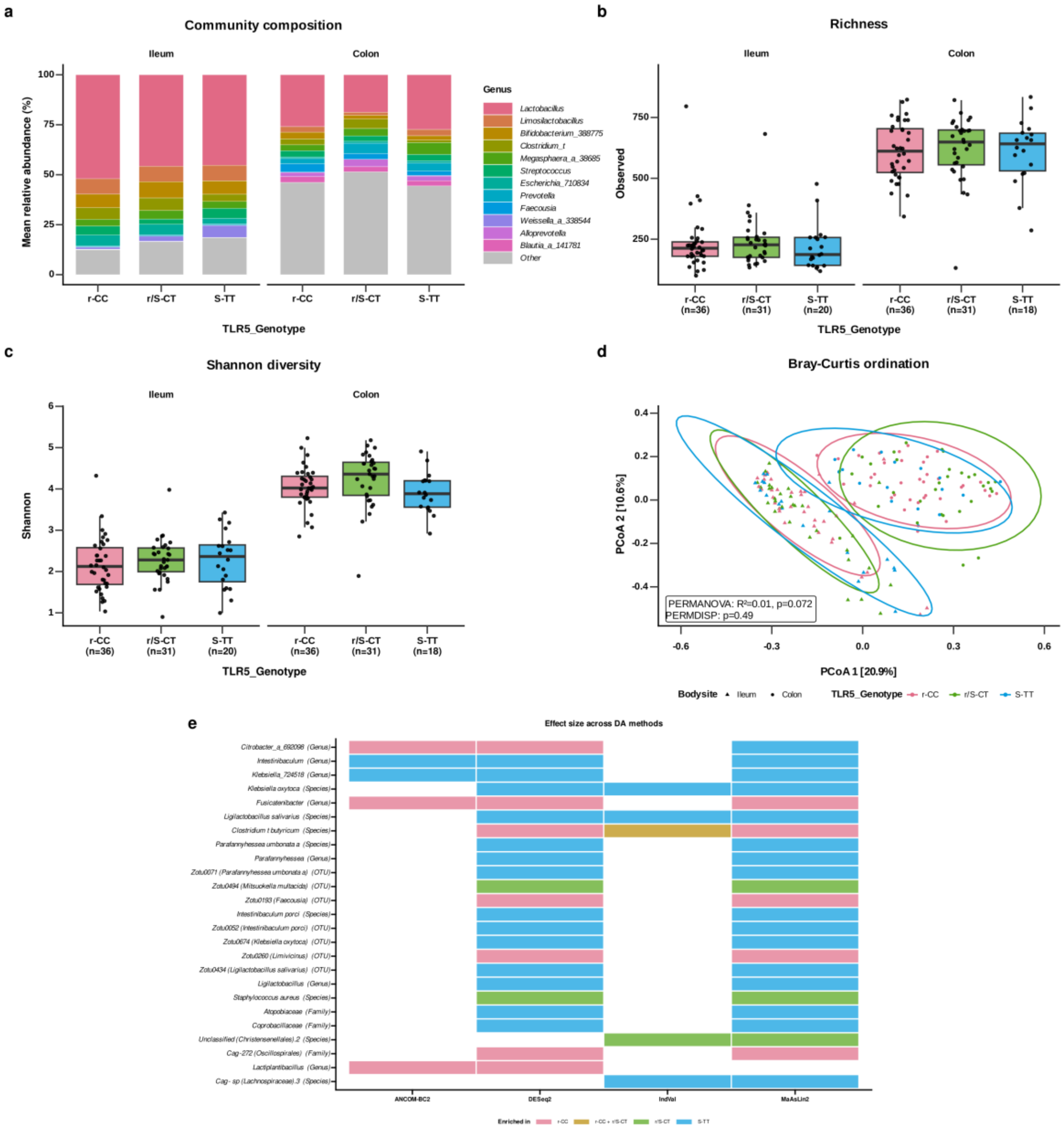


**Figure S11. Microbial community structure and differential abundance by TLR5 genotype (r-CC n = 72, r/S-CT n = 62, S-TT n = 38).** **a** Mean relative abundance of bacterial genera by TLR5 genotype and intestinal site (ileum and colon); less abundant taxa are grouped as “Other.” **b** Observed richness and **c** Shannon diversity by TLR5 genotype and intestinal site. Points represent individual samples, and boxes show the median and interquartile range. Statistical comparisons were performed using Kruskal–Wallis and pairwise Wilcoxon tests with Benjamini–Hochberg correction. **d** Principal coordinates analysis (PCoA) based on Bray–Curtis dissimilarities, annotated with PERMANOVA ($R^2 = 0.01$, $P = 0.072$) and PERMDISP ($P = 0.49$). Colors indicate TLR5 genotype, and point shapes indicate intestinal site. **e** Differentially abundant taxa identified across multiple methods (ANCOM-BC2, DESeq2, ALDEx2, and MaAsLin2), with colors indicating the genotype in which each taxon was enriched. Exact sample sizes, test statistics, adjusted P values, and model specifications are provided in the main report and supplementary tables.
